# Progressive AT8 phosphorylation remodels Tau–tubulin interactions and impairs microtubule assembly

**DOI:** 10.64898/2026.12.21.775819

**Authors:** Cynthia Lohberger, Clarisse Bridot, François-Xavier Cantrelle, Emmanuelle Boll, Diane Allegro, Denis Ptchelkine, Valérie Belle, Caroline Smet-Nocca, Pascale Barbier

## Abstract

Hyperphosphorylation of the microtubule-associated protein Tau is associated with microtubule (MT) dysfunction and neurofibrillary degeneration in Alzheimer’s disease, yet how distinct phosphorylation patterns within the AT8 region regulate Tau–tubulin and Tau–MT interactions remains unclear. Here, we combine site-specific enzymatic phosphorylation of full-length Tau with biophysical and computational methods to dissect the impact of progressive AT8 phosphorylation on tubulin organization, MT assembly, and lattice binding. Phosphorylation at S202, T205, and T212 reduces Tau affinity for preformed MTs and impairs MT assembly. Additional phosphorylation at S198 and S208 nearly abolishes MT polymerization and disrupts tubulin ring organization, while preserving substantial MT binding. Co-sedimentation and solution NMR reveal a concentration-dependent binding component and enhanced signal attenuation in distal N- and C-terminal regions. Our findings suggest that progressive AT8 phosphorylation perturbs the dynamic, multivalent interactions through which Tau organizes tubulin, with distinct consequences for MT assembly and lattice association.

## Introduction

The microtubule-associated intrinsically disordered protein Tau is a critical factor for the maintenance of neuronal architecture and axonal transport through its role in stabilizing microtubules (MTs) and modulating their dynamics^1,2^. Under physiological conditions, Tau function is regulated in part, by a dynamic balance between phosphorylation and dephosphorylation. However, in Alzheimer’s disease (AD) and related tauopathies, Tau hyperphosphorylation, is associated with altered interactions with the MT lattice, an increase in the pool of soluble cytosolic Tau, and ultimately, its assembly into neurofibrillary tangles (NFTs)^3,4^. Despite decades of research, the precise molecular mechanism by which specific phosphorylation patterns contribute to the transition from a physiological regulatory modification to a pathological driver remains a subject of intense investigation.

One of the main challenges arises from the large number of Tau phosphorylation sites: 85 putative phosphorylation sites, of which over 40 have been implicated in neurodegenerative disease^5^. Moreover, these modifications do not act independently but rather cooperate to regulate Tau function. For example, inhibiting phosphorylation at Ser199 and Thr217 in a Drosophila model prevents phosphorylation at Ser214^6,7^. Furthermore, the phosphorylation state of Tau is tightly regulated, with specific sites serving critical physiological functions. For instance, pT205 has been identified as a neuroprotective site that inhibits the toxicity of the Aβ peptide^8^. Beyond individual residues, certain phosphorylation sites (specifically T50, T69, T111, T181, and T205) emerge as “master sites” clustered within the N-terminus and the proline-rich region (PRR). Notably, preventing phosphorylation at these specific residues has been shown to block Tau hyperphosphorylation and preserve cognitive function in Alzheimer’s disease mouse models^9^. This observation suggests the presence of a hierarchical phosphorylation code that governs the different physiological and pathological states of Tau. Understanding this phosphorylation code is an essential milestone to develop new biomarkers and/or new effective therapies for tauopathies.

Among the numerous phosphorylation sites identified on Tau, the phosphorylated epitope recognized by AT8 antibody is arguably the most recognized pathological marker in clinical diagnostics. The presence of AT8-positive Tau in patients’ brains is strongly correlated with the progression of neurodegeneration and is used to define the Braak stages of AD pathology^10^. Besides this pathological role, phosphorylation of the AT8 epitope, principally on Ser202, has also been reported to be involved in normal rodent brain development^11–14^ and during mammalian hypothermia. Anesthesia has also been shown to induce reversible Tau hyperphosphorylation at the AT8 epitope^14–16^ demonstrating the implication of such epitope phosphorylation in Tau physiological function.

Structural studies have provided important insights into this phosphorylation cluster. The AT8 antibody recognizes Tau phosphorylated at Ser202 and Thr205 with substantially higher affinity when Ser208 is also phosphorylated. Interestingly, the triple phosphorylation confers AT8 binding remarkably similar to that of native paired helical filaments^17^. Consequently, AT8 immunoreactivity alone does not unambiguously distinguish between different phosphorylation patterns within this region of the PRR. At the structural level, NMR and molecular dynamics studies demonstrated that pSer202 and pThr205 induce the protein to form a bend around Gly207 stabilized by positively charged Arg209 and Arg211, preventing Tau protein aggregation^18^. The addition of phosphorylation at residue Ser208 likely remodels the electrostatic bond network and promotes Tau self-assembly^19–21^. Furthermore, Ser208 phosphorylation has recently emerged as a functionally and diagnostically significant Tau modification as it is associated with compromised microtubule integrity, it labels specific Tau strains, and serves as a faithful reporter of NFT maturation^22^. These observations suggested a pivotal role of pSer208 in the pathological conversion of Tau. However, little is known about how the progressive accumulation of phosphorylations within the AT8 region affects Tau’s physiological interactions with tubulin and microtubules. Recent reconstitution and live-neuron studies have linked disease-associated hyperphosphorylation within the projection domain and PRR to the loss of cooperative Tau envelopes on microtubules and early axonal transport defects prior to aggregation^23^. Whether phosphorylation restricted to the AT8 region differentially affects the ability of Tau to promote tubulin assembly and its interaction with preformed microtubules remains poorly understood.

In a previous study, we characterized the conformational and dynamic consequences of progressive AT8 phosphorylation in full-length Tau in solution^24^. Addressing this question required homogeneous Tau species carrying authentic site-specific phosphorylation patterns rather than phosphomimetic substitutions. We therefore generated a series of site-specifically phosphorylated Tau variants to dissect the gradual cumulative contributions of residues within and around the AT8 phosphorylated cluster (S198, S202, T205, S208, and T212) (Fig. S1). Here, we sought to determine how these phosphorylation patterns influence the functional and molecular properties of Tau interactions with tubulin at different stages of assembly. Using an integrative biophysical approach combining turbidimetry, co-sedimentation assays, analytical ultracentrifugation, cryo-electron microscopy and NMR spectroscopy, associated with computational simulations, we systematically investigated how progressive AT8 phosphorylation affects Tau-mediated tubulin oligomerization and microtubule assembly, as well as the binding and dynamic properties of Tau associated with preformed microtubules.

## Results

### Progressive AT8 phosphorylation impairs MT assembly

To investigate the functional consequences of progressive phosphorylation within the AT8 cluster, we used a previously engineered full-length Tau variant (p-state 0) in which 16 serine and threonine residues targeted by CDK2/cyclin A and GSK3β outside the region of interest were substituted with alanine. As previously described^19,24^, phosphorylation by CDK2/cyclin A generated p-state 1, carrying phosphorylations at S202, T205, and T212, whereas subsequent phosphorylation by GSK3β introduced two additional phosphorylations at S198 and S208, yielding p-state 2 (Fig. 1a). Similarly, p-state 0 and its phosphorylated forms, p-state 1 and p-state 2, exhibited stable hydrodynamic radii over 11 days of incubation at 37 °C, with no detectable accumulation of oligomeric or aggregated species (Supplementary Fig. S2). Thus, irrespective of their phosphorylation state, all Tau variants remained predominantly monomeric in solution over incubation periods far exceeding the duration of the subsequent functional assays.

**Fig. 1:**
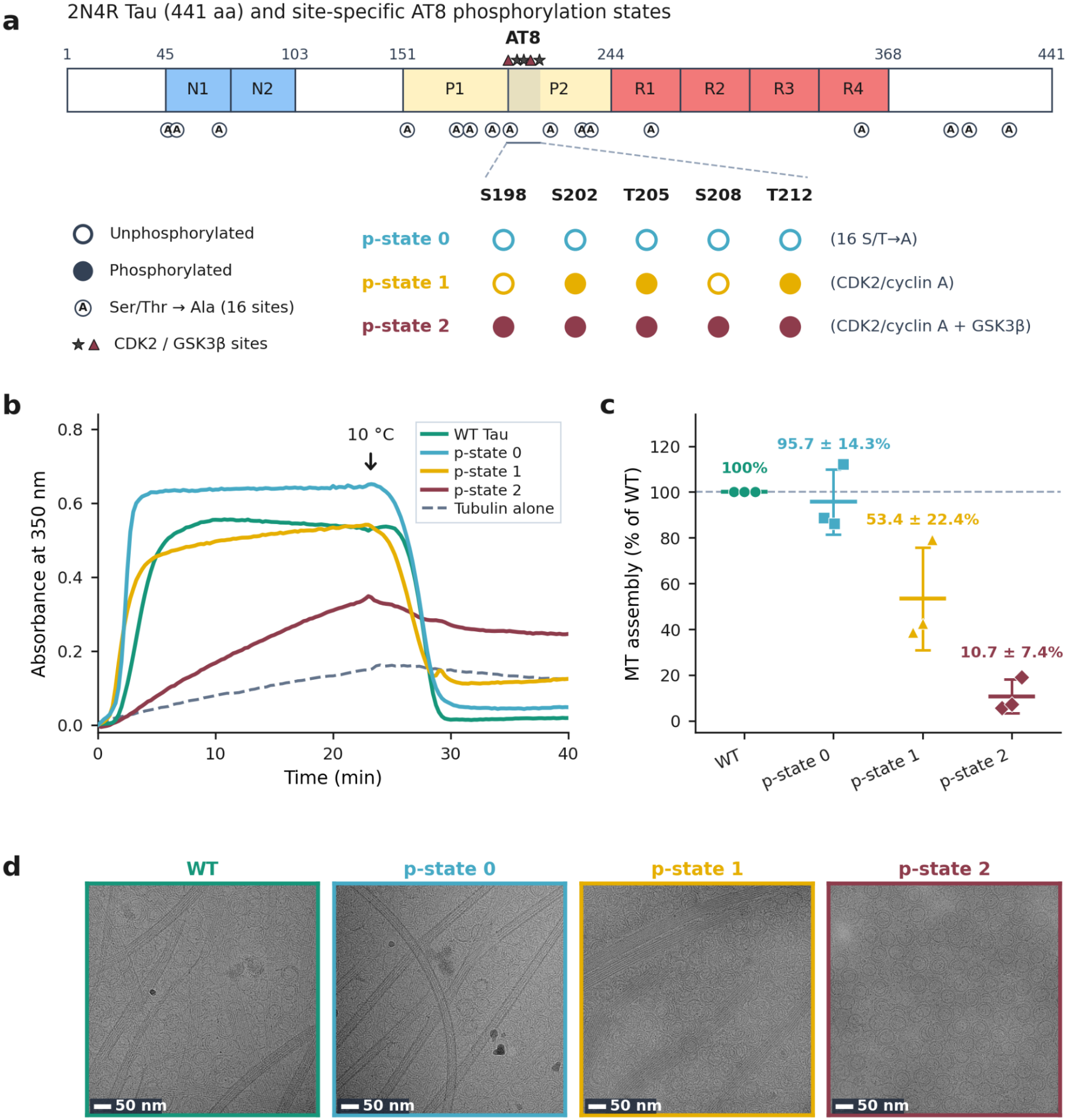
Progressive AT8 phosphorylation impairs Tau-mediated microtubule assembly. **a**, Schematic overview of full-length 2N4R Tau (441 residues; N-terminal inserts N1–N2, proline-rich regions P1–P2, microtubule-binding repeats R1–R4, and C-terminal domain) highlighting the 16 Ser/Thr-to-Ala substitutions (circled A) and the three engineered phosphorylation states within the AT8 cluster: unphosphorylated p-state 0 (16 S/T→A background; sky blue), CDK2/cyclin A-phosphorylated p-state 1 (pS202/pT205/pT212; yellow gold), and sequentially CDK2/cyclin A + GSK3β-phosphorylated p-state 2 (pS198/pS202/pT205/pS208/pT212; plum). Open and filled circles denote unphosphorylated and phosphorylated sites, respectively; stars and triangles above P2 mark CDK2/cyclin A and GSK3β target sites. **b**, Representative turbidimetry time courses at 350 nm recorded at 37 °C for 25 µM tubulin in the presence of 18 µM WT Tau (bluish green), p-state 0 (sky blue), p-state 1 (yellow gold), p-state 2 (plum), or tubulin alone (dashed grey). The arrow indicates cooling to 10 °C to induce cold-sensitive microtubule depolymerization. **c**, Relative microtubule assembly activity (% of internal WT Tau control) quantified from reversible Δ*A*₃₅₀ (maximum absorbance plateau at 37 °C minus minimum absorbance after depolymerization at 10 °C) across *n* = 3 independent tubulin and Tau preparations (WT: 100%; p-state 0: 95.7 ± 14.3%; p-state 1: 53.4 ± 22.4%; p-state 2: 10.7 ± 7.4%). Symbols show individual experimental replicates; horizontal bars and error bars represent mean ± s.d.; the horizontal dashed line marks 100% (paired WT reference). **d**, Representative cryo-EM micrographs recorded at 37 °C for WT Tau, p-state 0, p-state 1, and p-state 2. Scale bars, 50 nm.

We previously demonstrated that Tau is not only a microtubule stabilizer but also a potent inducer of microtubule assembly from purified αβ-tubulin dimers in the absence of assembly-promoting cofactors (e.g., glycerol or magnesium) *in vitro*^25^. We exploited this property to evaluate how progressive phosphorylation within the AT8 cluster (Fig. 1a) affects Tau-mediated microtubule formation by monitoring assembly at 37 °C by turbidimetry at 350 nm, followed by cooling to 10 °C to verify cold-sensitive microtubule depolymerization (Fig. 1b). To discriminate microtubule formation from cold-insensitive tubulin aggregation, we quantified for each variant the reversible absorbance change (Δ*A*₃₅₀) associated with microtubule mass, as the difference between the maximum absorbance plateau at 37 °C and the minimum absorbance reached after depolymerization at 10 °C, normalized to the WT Tau control of each independent preparation (Fig. 1c).

WT Tau triggered rapid microtubule polymerization reaching a stable plateau that returned to baseline upon cooling to 10 °C (Fig. 1b). The unphosphorylated variant p-state 0 displayed comparable kinetics of microtubule assembly and disassembly (Fig. 1b,c), confirming that the 16 alanine substitutions introduced outside the AT8 cluster do not impair microtubule-nucleating activity. In contrast, progressive AT8 phosphorylation strongly impaired Tau-driven assembly. Triple phosphorylation at S202, T205, and T212 (p-state 1) reduced reversible microtubule formation to 53.4 ± 22.4% of WT Tau activity, whereas additional phosphorylation at S198 and S208 (p-state 2) nearly abolished microtubule assembly, retaining only 10.7 ± 7.4% of WT Tau activity (Fig. 1c). Notably, the slow increase in turbidity observed for p-state 2 at 37 °C was largely insensitive to cooling, consistent with cold-insensitive thermal denaturation/aggregation of free tubulin, similar to the tubulin-alone control.

Cryo-EM imaging at 37 °C corroborated the turbidity measurements (Fig. 1d). Both WT Tau and p-state 0 promoted the formation of abundant, long, straight, and well-organized microtubules accompanied by occasional tubulin rings. In contrast, p-state 1 produced markedly fewer microtubules amidst abundant tubulin rings, whereas p-state 2 generated almost exclusively tubulin rings and incomplete oligomeric assemblies with only sparse microtubules. Together, the collapse of cold-reversible turbidity (leaving predominantly cold-insensitive denaturation comparable to tubulin alone) and the persistence of tubulin rings and incomplete oligomers at 37 °C in cryo-EM show that progressive AT8 phosphorylation (particularly upon addition of pS198 and pS208) prevents productive microtubule assembly.

To distinguish whether progressive AT8 phosphorylation directly alters Tau-induced tubulin oligomerization or specifically impairs the transition from oligomers to microtubules, we next investigated how these phosphorylation states affect tubulin assembly under non-microtubule-forming conditions.

### AT8 phosphorylation disrupts Tau-induced tubulin rings

The progressive impairment of Tau-mediated microtubule assembly prompted us to investigate whether AT8 phosphorylation also affects the ability of Tau to promote interactions between tubulin dimers. We previously demonstrated that, at 20° C and in the absence of tubulin assembly-promoting cofactors, Tau induced the assembly of tubulin dimers into characteristic tubulin rings that have been proposed to act as early on-pathway intermediates prior to microtubule nucleation^26^. These ring formations can be quantified by sedimentation velocity analytical ultracentrifugation (AUC)^25,27^. We used this property to determine how differential phosphorylation of the AT8 epitope affects the Tau/tubulin interaction.

Under these conditions, tubulin alone (10 µM) was predominantly present as dimers (85 %) with a sedimentation coefficient of 5.8 ± 0.5 S^25^, with a minor population (15%) of higher-molecular-weight species at 9 S, arising from partial protein denaturation during centrifugation (Fig. S3a). In the presence of WT Tau at a Tau/tubulin molar ratio of ∼0.35, the free tubulin dimer peak decreased concurrently with an increase in species around 9 S and the appearance of a prominent peak at 30–35 S corresponding to tubulin oligomers and tubulin rings, respectively (Fig. S3a). Because Tau-induced small tubulin oligomers and denaturation-derived tubulin aggregates both sediment around 9 S and cannot be resolved independently, we tracked tubulin recruitment by quantifying the remaining free tubulin dimer fraction (integration of the 5–6 S peak, expressed as a percentage of total sedimenting tubulin) as a function of the Tau/tubulin molar ratio (Fig. S3c). Unphosphorylated p-state 0 yielded comparable sedimentation profiles at a matched molar ratio (∼0.35; Fig. S3a), similar concentration-dependent dimer depletion (Fig. S3c), and abundant tubulin rings in cryo-EM at a 0.5 molar ratio (Fig. S3b), confirming that the 16 alanine substitutions do not impair Tau-induced tubulin ring assembly. Similar experiments with increasing Tau/tubulin ratio were done to evaluate how progressive AT8 phosphorylation affects Tau-mediated tubulin oligomerization prior to microtubule assembly (Fig. 2a,b). At a matched molar ratio of ∼0.7 (Fig. 2a), p-state 0 and p-state 1 markedly reduced the free tubulin dimer peak relative to tubulin alone, whereas p-state 2 left a larger fraction of soluble dimers unrecruited. In the tubulin ring region (25–55 S; Fig. 2a), progressive phosphorylation also shifted the ring peak toward lower sedimentation coefficients, from 42.6 S for p-state 0 to 39.5 S for p-state 1 and 36.0 S for p-state 2.

**Fig. 2:**
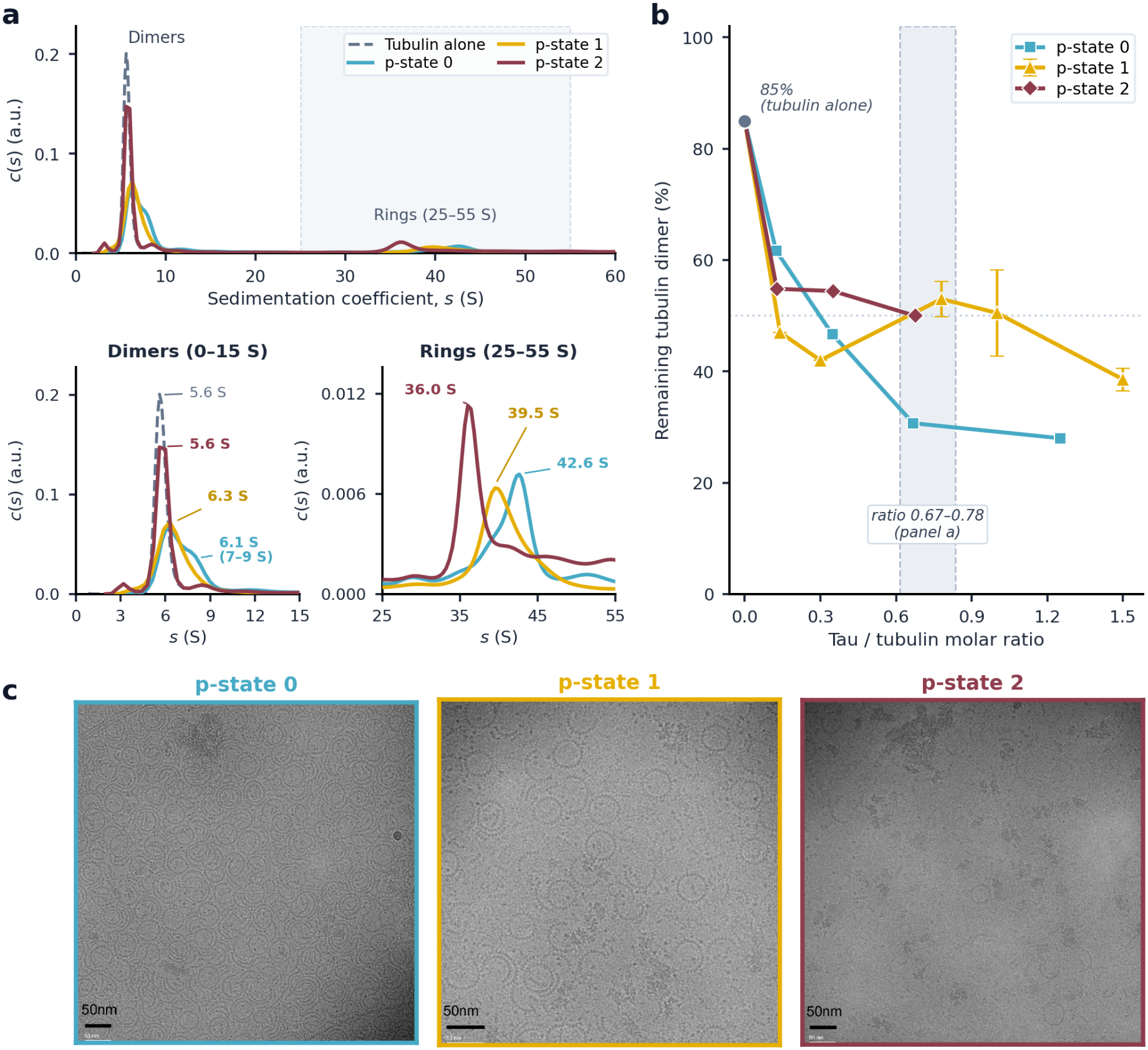
Progressive AT8 phosphorylation alters Tau-induced tubulin dimer recruitment and oligomer organization. **a**, Representative sedimentation coefficient distributions *c*(*s*) recorded at 20 °C by sedimentation velocity AUC experiment for tubulin alone (10 µM; dashed grey, analyzed over 0.8–20 S) and in the presence of p-state 0 (sky blue), p-state 1 (yellow gold), or p-state 2 (plum) at a matched Tau/tubulin molar ratio of ∼0.7 (0.67 for p-state 0, 0.78 for p-state 1, and 0.68 for p-state 2). Both the 5-6 S and the 25–55 S regions are magnified, highlighting the loss of dimers, the appearance of tubulin oligomers and the progressive shift of the peak associated with tubulin rings from 42.6 S (p-state 0) to 39.5 S (p-state 1) and 36.0 S (p-state 2). **b**, Remaining tubulin dimer fraction, expressed as a percentage of total sedimenting tubulin and determined by integration of the 5–6 S peak, as a function of the Tau/tubulin molar ratio for p-state 0 (sky blue squares), p-state 1 (yellow gold triangles; error bars represent s.d. of duplicate experiments at ratios 0.78, 1.00, and 1.50), and p-state 2 (plum diamonds) starting at 85% free dimer for tubulin alone at molar ratio 0. The shaded grey band highlights the matched Tau/tubulin molar ratio window (0.67–0.78) shown in **a**; the horizontal dotted line marks 50% remaining dimer. **c**, Representative cryo-EM micrographs recorded at 20 °C of 10 µM tubulin incubated with 5 µM (Tau/tubulin molar ratio = 0.5) of p-state 0, p-state 1, or p-state 2 (additional fields are provided in Supplementary Fig. S4). Scale bars, 50 nm.

Tracking the disappearance of free tubulin dimers (5–6 S, % remaining dimer) revealed two distinct regimes (Fig. 2b). At low Tau/tubulin ratios (0.12–0.35), both p-state 1 (47% and 42% remaining dimer) and p-state 2 (55% and 54%) promoted tubulin dimer recruitment with an efficiency comparable to unphosphorylated p-state 0 (62% and 47%). Notably, whereas p-state 2 retained a narrow, symmetric free-dimer peak centered at 5.6 S identical to tubulin alone, p-state 1 displayed a broadened and right-shifted peak (∼6.3 S) reflecting unresolved dimer–oligomer exchange (Fig. 2a). However, at higher ratios, phosphorylated variants reached a higher remaining-dimer plateau than p-state 0: whereas p-state 0 depleted free dimers down to 30.7% at a molar ratio of 0.67 (and 28.0% at 1.25), both phosphorylated variants stalled near ∼50% remaining dimer.

Because quantifying dimer depletion (like integrating the 9–50 S region) does not distinguish well-formed tubulin rings from smaller oligomers or amorphous assemblies, we examined their morphology by cryo-EM at a Tau/tubulin molar ratio of 0.5 (Fig. 2c; Supplementary Fig. S4). Whereas both p-state 0 and p-state 1 promoted the formation of abundant, regular tubulin rings, fewer complete rings were observed in the presence of p-state 2, together with an enrichment in irregular oligomeric and amorphous assemblies. Thus, despite their relatively similar effects on the overall extent of tubulin oligomerization, the two phosphorylated variants differed in their ability to promote the formation of structurally organized tubulin assemblies.

Together, these results suggest that progressive AT8 phosphorylation affects not only the extent of Tau-mediated tubulin oligomerization but also the organization of the resulting assemblies, with the latter effect being particularly apparent upon additional phosphorylation at S198 and S208.

### AT8 phosphorylation alters MT affinity and stoichiometry

To determine whether the loss of Tau-mediated microtubule assembly reflected a loss of binding to preformed microtubules, we quantified Tau binding to paclitaxel-stabilized microtubules using co-sedimentation assays. Paclitaxel-stabilized microtubules (5 µM tubulin, 7.5 µM paclitaxel) were mixed with increasing concentrations of either WT Tau or the engineered Tau variants (1.5 to 20 µM). Following ultracentrifugation through a glycerol cushion, pellet fractions (containing free and Tau-bound MTs) and supernatant fractions (containing free Tau and unpolymerized tubulin) were quantified by SDS-PAGE densitometry (Fig. S5). Binding isotherms were generated by plotting the fractional saturation B of microtubules by Tau (*B* = [Tau]_bound_/[Tubulin]) as a function of free Tau concentration ([Tau]_free_).

To directly compare binding parameters across all variants on a common concentration scale, the co-sedimentation isotherms were plotted on a logarithmic [Tau]_free_ axis and fitted with a reference one-site binding model (Fig. 3a–c; linear-scale isotherms, alternative fits, and residuals are provided in Supplementary Fig. S6). WT Tau bound to stabilized MTs with high equilibrium affinity (apparent *K_D_* = 18.9 ± 7.8 nM; apparent maximal binding stoichiometry *B*_max_ = 0.58 ± 0.03), and unphosphorylated p-state 0 exhibited comparable parameters (*K_D_* = 42.1 ± 18.5 nM; *B*_max_ = 0.49 ± 0.02), confirming that the alanine substitutions do not substantially alter equilibrium binding to preformed MTs (Fig. 3a–c). Progressive phosphorylation markedly reshaped Tau binding properties: triple phosphorylation in p-state 1 reduced apparent affinity roughly seven- to fifteenfold relative to p-state 0 and WT (*K_D_* = 286 ± 101 nM; *B*_max_ = 0.64 ± 0.05). Notably, additional phosphorylation at S198 and S208 in p-state 2 produced only a modest further increase in the apparent dissociation constant from the reference one-site fit (*K_D_* = 459 ± 140 nM), while elevating the apparent binding stoichiometry (*B*_max_ = 0.70 ± 0.05) and exhibiting systematic deviation from simple saturation at higher free Tau concentrations (Fig. 3a–c). Comparing relative MT assembly activity from turbidimetry with apparent *K_D_* values highlights a negative correlation with apparent *K_D_*, reflecting a non-linear coupling between equilibrium affinity and assembly efficiency (Fig. 3d). Whereas transition from p-state 0 to p-state 1 reduced both affinity and assembly efficiency, further phosphorylation to p-state 2 nearly abolished de novo MT assembly (10.7 ± 7.4% of WT; compared with 53.4 ± 22.4% for p-state 1 and 95.7 ± 14.3% for p-state 0) despite preserving equilibrium lattice binding comparable to p-state 1.

**Fig. 3:**
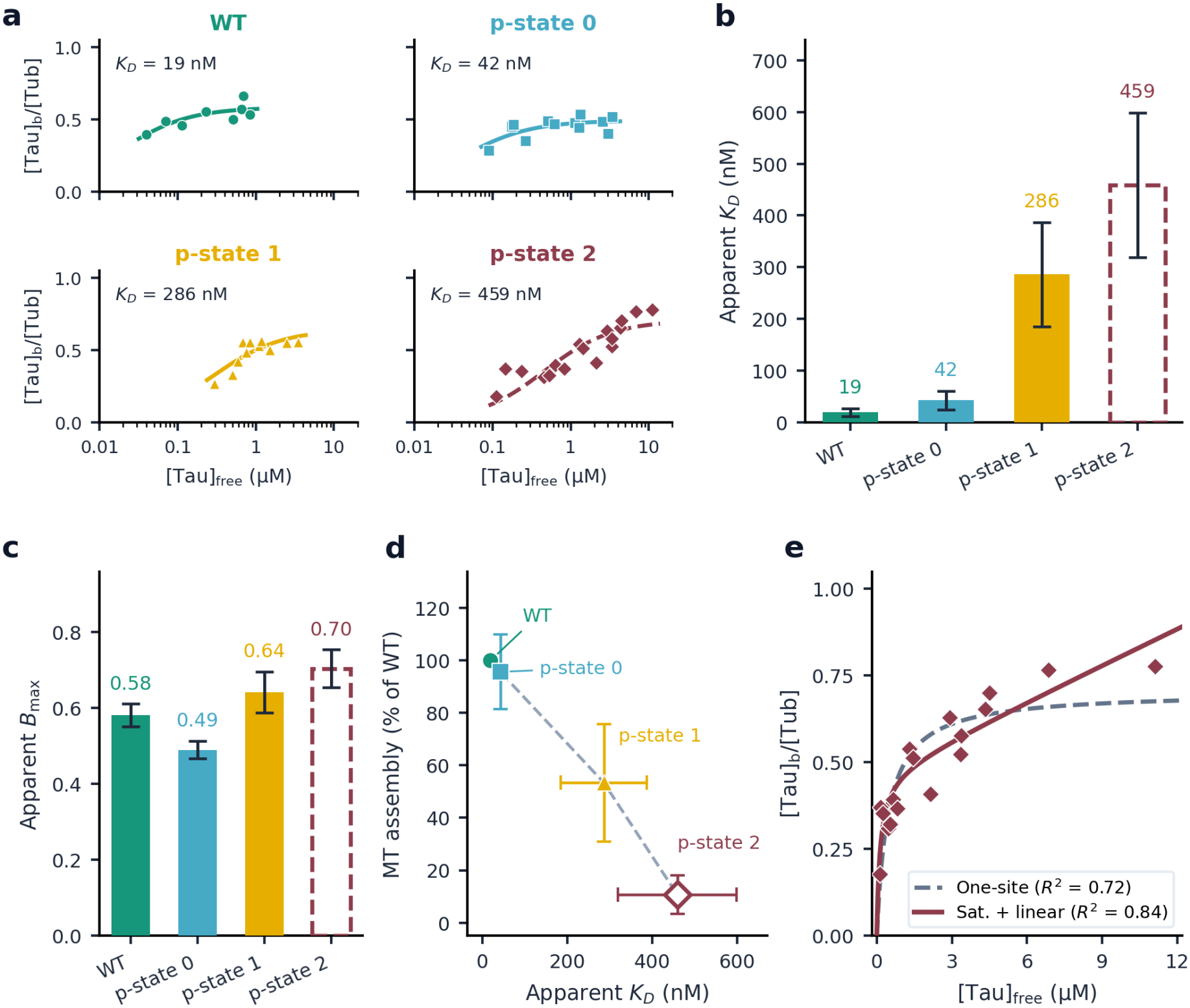
Progressive AT8 phosphorylation differentially affects Tau binding to microtubules and microtubule assembly. **a**, Co-sedimentation isotherms of WT Tau (bluish green circles), p-state 0 (sky blue squares), p-state 1 (yellow gold triangles), and p-state 2 (plum diamonds) with paclitaxel-stabilized microtubules (5 µM tubulin, 7.5 µM paclitaxel; compiled from n = 3 independent experiments), plotted against log[Tau]_free_ and fitted with a reference one-site model (B = Bmax·[Tau]_free_ / (*K_D_* + [Tau]_free_)). The dashed line for p-state 2 denotes a model-dependent reference fit due to systematic deviation from saturation (linear-scale isotherms, multi-model fits, and residuals in Supplementary Fig. S6). **b**, **c**, Apparent dissociation constants (b) and maximal binding stoichiometries (**c**) from the one-site fit. Dashed bars indicate model-dependent estimates for p-state 2; error bars show fit s.e. **d**, Relative microtubule assembly activity (% of WT from Fig. 1c; mean ± s.d., n = 3 independent preparations) versus apparent *K_D_* (± fit s.e.), illustrating non-linear coupling between equilibrium affinity and de novo assembly (Spearman’s ρ = −1.000, n = 4 variants, one-sided p = 0.042; dashed guide lines; open diamond, model-dependent p-state 2 estimate). **e**, Binding-model analysis of p-state 2 comparing the reference one-site fit (grey dashed line, R² = 0.72, RSS = 0.135) with the saturable plus linear model (B = Bmax·x / (*K_D_* + x) + α·x; plum solid line, R² = 0.84, RSS = 0.079, ΔAICc = −5.65, 41.6% RSS reduction, F(1,14) = 9.97, p = 0.0070), resolving a saturable component (Bmax = 0.47 ± 0.05, *K_D_* = 132 ± 65 nM) and a linear regime (α = 35,000 ± 9,000 M⁻¹).

To objectively evaluate the non-saturating behavior of p-state 2, we compared four binding models across all variants—one-site binding, Hill binding, two-site binding, and a saturable plus linear component model (*B* = *B*_max_·*x* / (*K_D_* + *x*) + α·*x*, where *x* = [Tau]_free_)—using the corrected Akaike information criterion (AICc), residual sum of squares (RSS), residual distributions, and extra sum-of-squares *F*-tests (Fig. 3e; Supplementary Fig. S6). For WT, p-state 0, and p-state 1, the reference one-site model remained the most adapted model, whereas the two-site model was degenerated or overparameterized and adding a linear term provided no statistical improvement (α converged to 0 M^−1^ for p-state 0 and p-state 1, *p* = 1.00; ΔAICc > +4.7 across all three variants; WT *p* = 0.81). For p-state 2, although a Hill fit reduced the residual sum of squares (RSS), the resulting parameters were unidentifiable as both the maximum binding capacity *B*_max_ and the half-saturation concentration K_0.5_ diverged, and a two-site model yielded poorly constrained dissociation constants (parameter standard errors > 100%). In contrast, introducing an empirical concentration-dependent linear component significantly and selectively improved the fit for p-state 2 (ΔAICc = −5.65; 41.6% reduction in RSS from 0.135 to 0.079; *R*^2^ increasing from 0.72 to 0.84; extra sum-of-squares *F*-test, *F*(1,14) = 9.97, *p* = 0.0070; Fig. 3e). This composite model resolved a saturable binding component with a stoichiometry closely matching unphosphorylated p-state 0 (*B*_max_ = 0.47 ± 0.05; *K_D_* = 132 ± 65 nM) alongside an additional concentration-dependent association regime (α =35,000 ± 9,000 M^−1^). Rather than attributing this empirical term solely to non-specific binding, these findings are compatible with altered Tau organization at the MT surface, low-affinity secondary recruitment, or co-sedimentation of higher-order assemblies at elevated Tau concentrations. Consistent with this interpretation, interpolated binding levels at matched low free Tau concentrations (0.1 µM) confirm reduced binding for both phosphorylated states, whereas bound fractions converge across variants by 1.0 µM (Supplementary Fig. S6i,j). Together, these results demonstrate that the major decrease in Tau affinity for stabilized MTs occurs upon transition to p-state 1, whereas additional phosphorylation at S198 and S208 in p-state 2 alters the binding mode on the MT lattice without substantially reducing apparent equilibrium affinity.

### AT8 phosphorylation remodels MT-bound Tau dynamics by NMR

The interaction between Tau and microtubules can be investigated by solution-state NMR despite the very large molecular weight of the Tau-MT complex, as first demonstrated by Sillen et al^28^. In this approach, residues directly involved in MT binding, together with neighboring residues, undergo a marked increase in transverse relaxation upon association with the MT lattice, resulting in severe line broadening and the disappearance of their resonances from the 2D TROSY spectrum (Fig. 4, Fig. S7). In contrast, residues that remain sufficiently mobile retain detectable resonances, allowing residue-specific mapping of the Tau regions that remain dynamic upon MT binding.

**Fig. 4:**
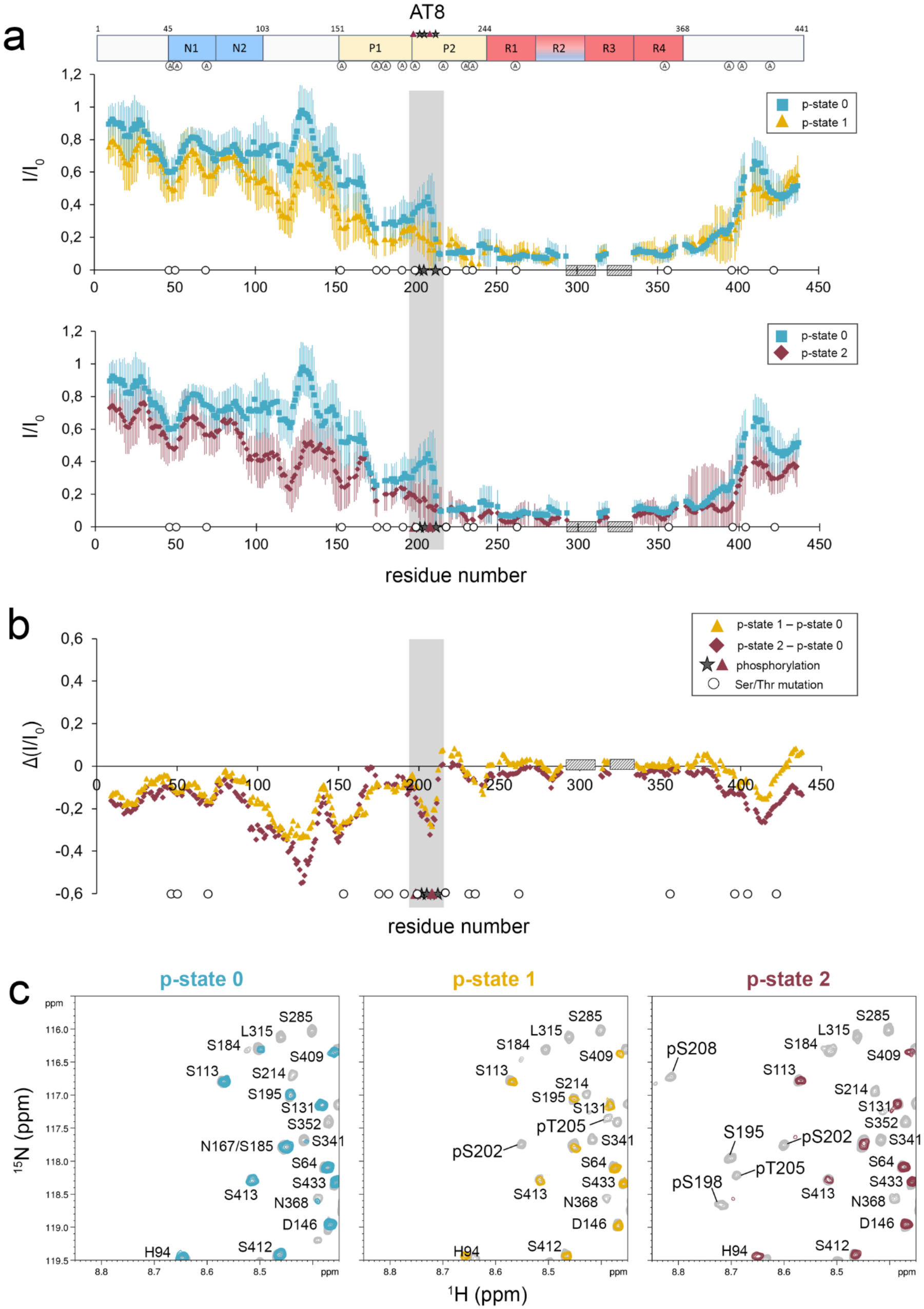
Effect of AT8 phosphorylation on the interaction of Tau with paclitaxel-stabilized microtubules monitored by solution NMR. **a**, Residue-specific intensity ratios (I/I₀) measured from ^1^H-^15^N TROSY spectra of Tau (at 20 µM) recorded at 20° C in the absence (I₀) and presence (I) of paclitaxel-stabilized microtubules at a Tau:tubulin ratio of 1:2. The unphosphorylated Tau variant (p-state 0) is shown in sky blue, and phosphorylated variants p-state 1 in yellow gold, and p-state 2 in plum. Black stars and plum triangles denote residues phosphorylated by CDK2 and GSK3β, respectively, within and adjacent to the AT8 region (shaded region) whereas white dots indicate alanine substitutions introduced to prevent phosphorylation outside the targeted region. Each data point represents the average I/I₀ value calculated over a sliding window of nine consecutive residues (residue *i* ± 4). Error bars represent the standard deviation across the nine-residue sliding window, reflecting local residue-to-residue variability rather than dispersion across independent experimental replicates. Unaveraged residue-specific I/I₀ values are provided in Supplementary Figure S8. **b,** Differential effect of AT8 phosphorylation on Tau-microtubule interaction. Differences in residue-specific intensity ratios (Δ(I/I₀)) relative to the unphosphorylated Tau variant are shown in yellow gold for (p-state 1 − p-state 0) and in plum for (p-state 2 − p-state 0). **c,** Representative regions of the ^1^H–^15^N TROSY spectra illustrating phosphorylation-dependent changes in resonance intensities in the presence of microtubules. Spectra recorded in the presence of paclitaxel-stabilized microtubules are shown in sky blue for p-state 0, yellow gold for p-state 1, and plum for p-state 2, with the corresponding spectra of the free Tau variants shown in grey. Selected resonance assignments are indicated. The phosphorylation-dependent attenuation of resonance intensities reflects changes in the dynamic and/or interaction properties of Tau in the presence of microtubules.

We applied this approach to determine whether progressive phosphorylation within the AT8 phosphorylated cluster modifies its interaction with paclitaxel-stabilized microtubules. ^15^N-labelled Tau variants (20 µM) were incubated with preassembled paclitaxel-stabilized MTs (40 µM tubulin, 64.6 µM paclitaxel) at 20° C, and residue-specific intensity ratios (I/I₀) were determined by comparing TROSY spectra recorded in the presence and absence of MTs (Fig. 4a). Consistent with previous NMR studies of full-length Tau at the same Tau-to-tubulin molar ratio^29^, resonances within the MTBRs were almost completely broadened beyond detection owing to the strong interaction with the MT lattice. Nevertheless, resonances from the proline-rich region, including the AT8 phosphorylated cluster, remained detectable, although with reduced intensities relative to free Tau (Fig. 4c, Figs. S7–S8). This indicates that the AT8 region retains sufficient mobility to be monitored by solution NMR while still experiencing the influence of MT binding.

Comparison of the intensity profiles revealed a marked decrease in signal intensity within the AT8 region upon phosphorylation (Fig. 4a). This decrease was already detectable for p-state 1 and remained essentially unchanged for p-state 2, indicating that additional phosphorylation at Ser198 and Ser208 produced little further modification of the local NMR response within the AT8 phosphorylated cluster. In contrast, phosphorylation-dependent perturbations outside the AT8 region increased with progressive phosphorylation (Fig. 4a,b). In p-state 1, these long-range perturbations were primarily confined to the N-terminal region, whereas p-state 2 exhibited more pronounced perturbations within the N-terminal domain (residues 100-160), extending to the entire C-terminal region (residues 350-441), with particularly marked attenuation between residues 400 and 430.

To assess whether these differences in signal attenuation could be attributed to differences in MT-bound Tau populations, we estimated the bound fractions under the NMR conditions using the binding parameters derived from co-sedimentation experiments (Fig. 3). The one-site binding model predicted bound fractions of 94.4%, 95.8% and 95.1% for p-state 0, p-state 1 and p-state 2, respectively. For p-state 2, the combined saturable and linear binding model yielded a comparable estimate of 93.8% (see Methods, Supplementary Note 1 and Supplementary Table 1). Thus, despite their different apparent affinities for MTs, all three Tau variants were predicted to exhibit similarly high bound fractions under the NMR conditions.

The distinct residue-specific attenuation profiles observed despite these comparable predicted bound fractions suggest that progressive AT8 phosphorylation affects the dynamic properties of MT-associated Tau. Because NMR signal attenuation may arise from increased transverse relaxation, conformational exchange, or changes in local dynamics, these data indicate that progressive AT8 phosphorylation modifies the dynamic behavior of Tau upon MT binding without distinguishing between these possible mechanisms.

### Modeling predicts AT8-driven Tau–tubulin CTT repulsion

To complement our experimental observations, we generated residue-residue interaction maps between full-length 2N4R Tau and α/β-tubulin using FINCHES^30^ with the CALVADOS 2 force field^31^. Because CALVADOS 2 is specifically parameterized for intrinsically disordered regions (IDRs), our analysis focused on the disordered polyanionic C-terminal tails (CTTs) of α- and β-tubulin rather than their folded globular cores, directly matching the fuzzy electrostatic interface formed between tubulin CTTs and the Tau proline-rich region (PRR)^32,33^. Interaction matrices were computed for WT Tau, unphosphorylated p-state 0, and glutamate phosphomimetic models of p-state 1 (S202E/T205E/T212E) and p-state 2 (S198E/S202E/T205E/S208E/T212E) (Fig. 5; full-length pairwise maps in Supplementary Figs. S9–S12). Because the CALVADOS 2 implementation in FINCHES does not natively parameterize post-translational modifications, glutamate substitutions (carrying a −1 charge compared with −1.5 to −2 for bona fide phosphoserine and phosphothreonine at physiological pH) provide a conservative lower-bound estimate of the electrostatic repulsion toward acidic tubulin CTTs.

**Fig. 5:**
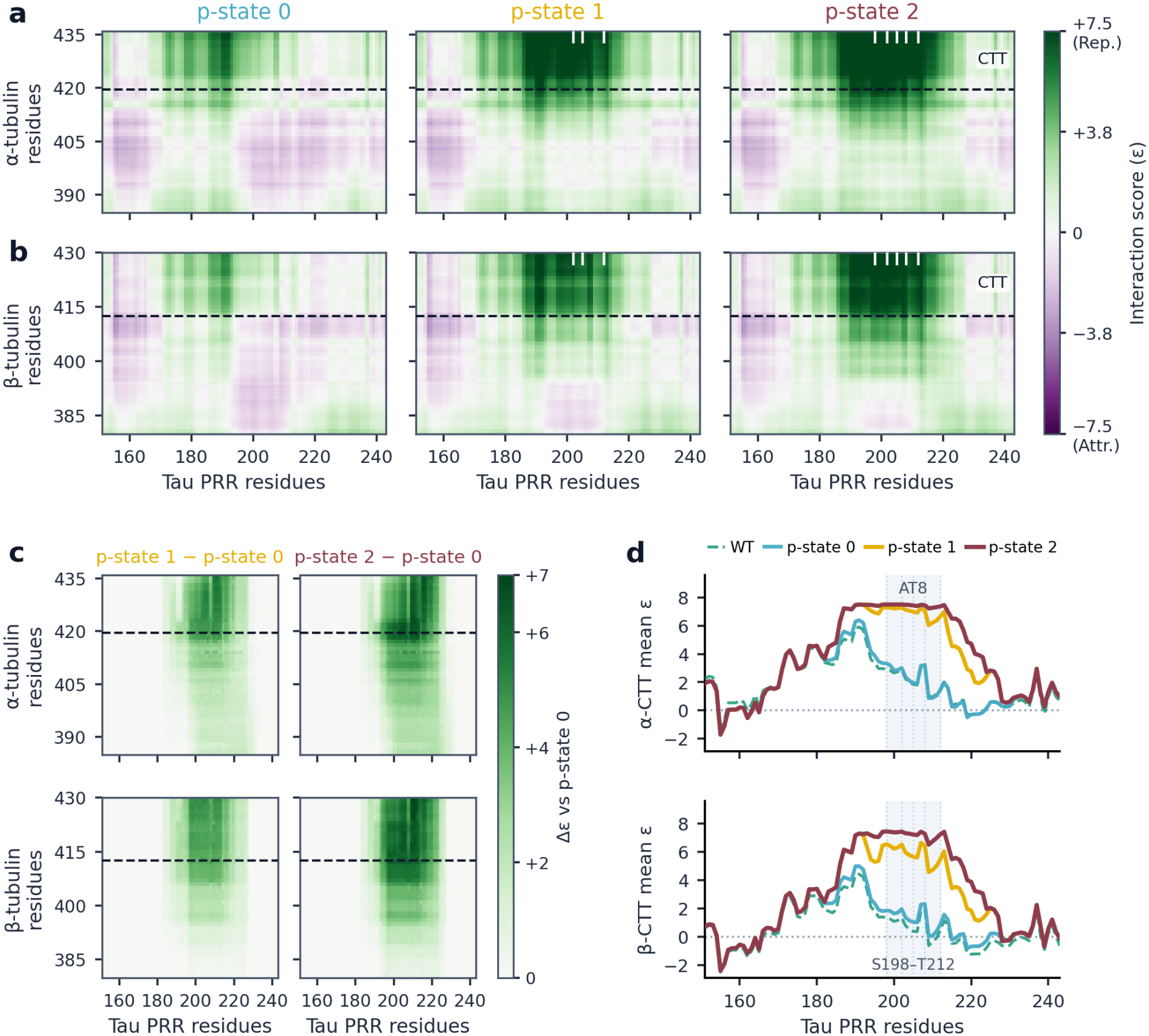
Progressive AT8 phosphorylation intensifies electrostatic repulsion between the Tau proline-rich region and tubulin C-terminal tails. **a**, b, Zoomed FINCHES/CALVADOS 2 interaction maps (ε) between the Tau proline-rich region (PRR, residues 151–243) and the C-terminal regions of α-tubulin (a, 31-residue sliding-window centers 385–436) and β-tubulin (b, window centers 380–430) for unphosphorylated p-state 0, p-state 1 (glutamate phosphomimetics at S202, T205, and T212), and p-state 2 (additional glutamate phosphomimetics at S198 and S208). Horizontal dashed lines delineate the disordered acidic C-terminal tails (CTTs; window centers ≥ 420 for α-tubulin and ≥ 413 for β-tubulin); white ticks along the top border mark modified AT8 sites. Purple and green denote attractive (ε < 0) and repulsive (ε > 0) interactions, respectively, displayed on a common scale capped at ±7.5. c, Differential interaction maps (Δε relative to p-state 0) for p-state 1 − p-state 0 (left) and p-state 2 − p-state 0 (right) against α-tubulin (top) and β-tubulin (bottom), isolating the localized repulsive shift across the AT8 cluster and its broadening upon S198/S208 modification. d, Mean interaction scores (ε) averaged across the α-CTT (top) and β-CTT (bottom) along the Tau PRR for WT Tau (dashed bluish green), p-state 0 (sky blue), p-state 1 (yellow gold), and p-state 2 (plum); the shaded vertical band highlights the AT8 cluster (S198–T212). Full-length pairwise maps are provided in Supplementary Figs. S9–S12.

Full-length interaction landscapes of WT Tau and unphosphorylated p-state 0 were nearly identical across the tubulin C-terminal regions, with conserved repulsive zones at Tau’s acidic N-terminus (∼residues 1–120) and extreme C-terminus (∼last 40 residues), confirming that the 16 alanine substitutions introduced outside the AT8 cluster do not substantially perturb the predicted electrostatic profile (Fig. 5d; Supplementary Fig. S9). Focusing on the interface between the Tau PRR (residues 151–243) and tubulin C-termini revealed a progressive electrostatic remodeling upon AT8 modification (Fig. 5a,b). Differential interaction maps relative to p-state 0 (Δε; Fig. 5c) and mean CTT interaction profiles along the PRR (Fig. 5d) isolated a strictly localized repulsive shift centered on the AT8 cluster (S198–T212). In p-state 1, phosphomimetic modification of S202, T205, and T212 already introduced strong repulsion toward the α-tubulin CTT and moderate repulsion toward the β-tubulin CTT (Fig. 5a–d). Additional modification of S198 and S208 in p-state 2 further broadened the repulsive zone across the α-CTT and markedly intensified repulsion across the β-CTT (expanding the strongly repulsive plateau across the entire S198–T212 cluster and saturating the +7.5 display bound; Fig. 5c,d). Because these predictions rely on singly charged glutamate proxies rather than *bona fide* dianionic phosphoresidues, they are interpreted qualitatively as a conservative electrostatic framework supporting our experimental observations.

## Discussion

Although AT8 phosphorylation is one of the most reliable pathological markers of Alzheimer’s disease, its functional consequences for Tau–microtubule (MT) interactions has remained poorly defined. We combined complementary experimental approaches to examine the effect of defined phosphorylation patterns within the AT8 region on Tau-driven MT and tubulin ring assembly from soluble dimers and equilibrium binding to preformed paclitaxel-stabilized MTs. Phosphorylation of S202, T205, and T212 (p-state 1) impaired MT and ring assembly while lowering affinity for stabilized MTs roughly tenfold. Unexpectedly, subsequent phosphorylation at S198 and S208 (p-state 2) nearly abolished Tau-induced MT formation despite a comparatively modest further loss in apparent affinity in the one-site model. Instead, these additional phosphorylation sites lead to an increase in apparent binding stoichiometry (*B*max = 0.70 ± 0.05) and deviate from simple one-site saturation through a selective concentration-dependent association component (α = 35,000 ± 9,000 M^-1^, *p* = 0.0070) superimposed on a p-state 0-like saturable component (*B*max = 0.47 ± 0.05). A comparable cumulative effect has been reported for the neighboring AT180 epitope (T231/S235) within a minimal Tau fragment, where dual phosphorylation further reduced MT assembly while preserving tubulin binding, whereas multisite phosphorylation of full-length Tau abolished both ring and MT formation^26^. Our engineered full-length system extends this principle by demonstrating that homogeneous phosphorylation restricted solely to the AT8 cluster is sufficient to disrupt tubulin ring organization and strongly reduces *de novo* microtubule assembly without abolishing equilibrium lattice binding.

Despite their markedly different capacities to induce MT assembly, p-state 1 and p-state 2 retained comparable abilities to recruit tubulin dimers at similar Tau/tubulin ratios. However, the lower sedimentation coefficients of the ring population observed at matched ratios (0.67–0.78, and consistently across all tested ratios for p-state 2), together with the qualitative differences observed by cryo-EM, suggest that AT8 phosphorylation also affects the supramolecular organization of tubulin. Recent structural and biophysical work has also underscored that Tau-organized tubulin oligomers and rings form functionally relevant intervening networks cross-bridging MT into bundles^34^. Moreover, crystallographic analysis of a Tau R3 fragment (encompassing PHF6) bound to soluble tubulin revealed a local binding mode distinct from the extended conformation observed for Tau on the MT lattice^35^. Furthermore, the geometry of tubulin oligomers and their ability to establish lateral contacts are important determinants of MT nucleation^36^. Together, these observations raise the possibility that progressive AT8 phosphorylation compromises the formation of assembly-competent tubulin oligomers, although their precise relationship to MT formation remains to be established.

Our NMR and co-sedimentation data provide complementary insights into the effects of progressive AT8 phosphorylation on Tau interactions with preformed MTs. Whereas local NMR attenuation within the AT8 motif was comparable for p-state 1 and p-state 2, long-range perturbations expanded markedly with phosphorylation: p-state 1 primarily affected the N-terminal projection domain, whereas p-state 2 propagated strong attenuation across both the N-terminal (residues 100–160) and C-terminal (residues 350–441) regions. Despite their different apparent affinities for stabilized MTs, the three Tau variants are predicted to exhibit similar bound fractions under the NMR conditions, owing to the high concentrations of both partners and the increased apparent binding capacity of the phosphorylated variants. Notably, both binding models predict a slightly higher free Tau population for p-state 2 than for p-state 1, contrasting with the more pronounced distal signal attenuation observed for p-state 2. Although these estimates remain to be experimentally validated under the NMR conditions, differences in the overall bound population alone are therefore unlikely to account for the observed attenuation profiles.

As NMR signal loss not only reflects binding, but also changes in local dynamics, transverse relaxation and conformational exchange, our observations suggest that progressive phosphorylation, rather than simply reducing affinity, reshapes the dynamic conformational ensemble of MT-bound Tau beyond the phosphorylated region. This is consistent with coarse-grained simulations showing phosphorylation-dependent redistribution of long-range intramolecular contacts in solution^24,33,37^.

In line with recent NMR studies of dynamic protein–microtubule complexes^38^, combining solution NMR on preformed paclitaxel-stabilized microtubules with cryo-EM of Tau-induced *de novo* assemblies (microtubules at 37 °C and tubulin oligomers and rings at 20 °C) provides complementary insights into both the dynamics of lattice-bound Tau and the resulting assembly morphologies associated with *bona fide* Tau phosphorylation.

Our phosphorylation-dependent long-range NMR perturbations directly complement recent single-molecule FRET and CALVADOS 3 analyses by Y. Fan *et al.*^39^. Their study showed that seven PRR phosphomimetic substitutions (Tau7E, including S202E and T205E) weaken long-range electrostatic contacts between the acidic N-terminal domain (NTD) and the basic PRR/MTBR in solution, expanding the NTD–PRR ensemble without substantially perturbing the C-terminal domain. Our TROSY NMR data on authentically phosphorylated Tau variants in the presence of stabilized MTs reveal that the N-terminal perturbations observed in p-state 1 are consistent with the weakening of NTD–PRR contacts previously reported in solution^24,39^. Additional phosphorylation at S198 and S208 in p-state 2 is associated with extensive C-terminal remodeling specifically upon lattice engagement. Therefore, phosphorylation-dependent NMR perturbations extend far beyond the MT-binding motifs previously identified within the regions flanking the repeat domain^40^. This observation raises the possibility that phosphorylation within the AT8 cluster modulates the dynamic engagement of distal MT-binding motifs with the MT lattice. Notably, the pronounced signal attenuation observed between residues 400 and 430 in both phosphorylated variants partially overlaps with the disease-associated PHF-1 phosphorylation cluster, raising the possibility of long-range conformational coupling between distinct phosphorylation hotspots of Tau upon MT association. Whether MT association preferentially stabilizes pre-existing conformations or induces additional phosphorylation-dependent rearrangements remains to be determined. Consistent with such flanking-domain allostery at the MT interface, Beaudet et al. showed that extensive phosphomimetic substitutions outside the MTBR (primarily in the PRR and C-terminus) reduce Tau binding even on expanded GMPCPP MTs lacking cooperative envelopes. This supports long-range regulation of MTBR–lattice engagement by flanking phosphorylation.

Complementing these NMR observations, FINCHES interaction maps and differential CTT profiles (Fig. 5) support a progressive remodeling of the fuzzy interface between Tau’s proline-rich region (PRR) and the polyanionic disordered C-terminal tails (CTTs) of tubulin. Molecular dynamics simulations indicate that tubulin CTTs actively fold back and wrap around bound Tau^32^, while experimental studies have established the contribution of the PRR to tubulin binding and polymerization^41,42^. Notably, the AT8 cluster, which we previously showed to undergo local rigidification upon phosphorylation, lies between two tubulin-interacting regions within the PRR (residues 165-179 and 224-239)^42^. Our results suggest that moderate electrostatic repulsion in p-state 1 weakens PRR–CTT contacts while preserving sufficient wrapping to support residual nucleation and MT formation. Transition to p-state 2 broadens and intensifies repulsion across both α- and β-tubulin CTTs (particularly across the β-CTT) disrupting this wrapping mechanism and severely impairing inductive MT polymerization. Consistent with our conservative glutamate-based FINCHES estimate, recent CALVADOS parameterizations explicitly incorporating *bona fide* dianionic phosphoserine and phosphothreonine residues confirm that authentic phosphorylation produces stronger electrostatic perturbations than glutamate phosphomimics^43^. Thus, even when restricted to the AT8 cluster, sequential phosphorylation by CDK2/cyclin A and GSK3β exerts functional effects beyond simple affinity reduction.

Increasing evidence indicates that disease-associated phosphorylation signatures encode discrete functional states rather than uniformly reducing MT binding^44,45^. Notably, X. Fan *et al.*^44^ showed that eukaryotic Tau preparations carrying comparable phosphate loads (∼5–6 phosphates per molecule, HEK293 versus Sf9 cells) display markedly different MT cooperativity and fibril assembly depending on their specific phosphorylation pattern. Within this framework, acquiring pS198 and pS208 in p-state 2 defines a mechanistic tipping point with little change in apparent equilibrium lattice affinity relative to p-state 1 but a severe impairment of *de novo* Tau-induced MT nucleation. This transition is also accompanied by an additional concentration-dependent binding regime and distal NMR perturbations, indicating phosphorylation-dependent reorganization of Tau on the MT surface.

Whereas broadly phosphorylated eukaryotic Tau preparations form soluble dimers and trimers in solution^44^, our AT8-restricted variants did not self-associate in solution for over 11 days at 37°C, indicating that modifications outside AT8 drive soluble oligomerization while AT8-restricted phosphorylation acts specifically at the tubulin/MT interface. Nevertheless, the additional concentration-dependent binding component for p-state 2, together with its enhanced distal NMR signal attenuation despite similar predicted bound fractions, raises the possibility of phosphorylation-dependent reorganization of Tau at the MT surface. Although the saturable component is predicted to dominate Tau binding under the NMR conditions, similar average binding densities do not necessarily imply equivalent binding modes or intermolecular organization at the MT surface.

Thus, rather than serving as a passive scaffold, the MT lattice may stabilize or select phosphorylation-dependent Tau conformations. Consistent with models invoking dynamic, multivalent PRR and MTBR binding modes that link physiological MT regulation to cooperative self-association^46^, X. Fan *et al.*^44^ reported that a pathological Sf9 phosphorylation signature enriched at S198, S202, S210, S352, and C-terminal sites, lowers MT affinity while enhancing cooperative Tau-Tau envelope formation on paclitaxel-stabilized MTs, albeit with reduced maximum binding capacity. Because our homogeneous AT8 p-state 2 variant preserves unmodified MTBRs for lattice anchoring, it retains saturable lattice binding comparable to p-state 0 alongside an additional concentration-dependent association regime, bridging the site-specific dissection gap noted by X. Fan *et al.*^44^. Conversely, Beaudet *et al.*^23^ demonstrated that extensive 14-site glutamate pseudo-hyperphosphorylation across the PRR/projection domain and C-terminus (E14, including S202, T205, and T212) disrupts cooperative Tau envelopes both *in vitro* and in live human iPSC-derived neurons, accelerating MT dissociation and perturbing kinesin- and lysosome-mediated axonal transport prior to aggregation. Together with the reciprocal coupling between MT lattice compaction and Tau envelope formation^47^, these findings highlight the sensitivity of MT-associated Tau organization to phosphorylation extent and distribution. Whether the additional binding component and enhanced distal NMR attenuation observed for p-state 2 reflect changes in intramolecular contacts, alternative Tau-tubulin interactions or intermolecular Tau-Tau association remains to be established. In particular, our data do not demonstrate whether AT8-restricted phosphorylation modulates cooperative Tau envelope formation.

The pronounced functional impairment and altered MT-associated behavior upon additional phosphorylation at S198 and S208 are particularly relevant in the context of GSK3β-mediated Tau hyperphosphorylation in AD. Priming by other kinases promotes subsequent phosphorylation by GSK3β, whose regulation is itself dependent on the phosphorylation state of its substrate^48^. We previously showed that sequential phosphorylation of full-length Tau by CDK2/cyclin A and GSK3β at more than 14 sites abolished its ability to promote tubulin polymerization, whereas phosphorylation restricted to the three sites of the C-terminal PHF-1 epitope only partially impaired this activity^49^. Our present results demonstrate that phosphorylation confined to the AT8 cluster is sufficient to largely reproduce this loss of function. Beyond this loss of physiological function, GSK3β-mediated phosphorylation also promotes aggregation-related properties of Tau, as phosphorylation of the PHF-1 epitope enhances the seeding activity of Tau fragments^50^, while GSK3β-phosphorylated full-length Tau can assemble into filaments structurally resembling AD paired helical filaments^49,50^.

Within this trajectory, Ser208 emerges as a pivotal switch, as it has previously been implicated in promoting Tau fibrillization with the AT8 phospho-epitope^19^, and associated with mature tangles and disease-specific conformers^22^. Phosphorylation of S208, together with S198, here coincides with the severe impairment of MT assembly. Consistent with a broader link between PRR-containing phosphorylation signatures and self-assembly, X. Fan *et al.*^44^ showed that an Sf9 phosphorylation pattern enriched at S198, S202, and S210 alongside MTBR (S352) and C-terminal sites accelerates filament co-assembly threefold. Whether the altered interactions with tubulin and MTs observed here contribute to the acquisition of aggregation-prone Tau conformations remains an open question. Notably, our AT8-restricted 2N4R variants remained predominantly monomeric in solution, suggesting that the functional and molecular consequences of progressive AT8 phosphorylation revealed here emerge primarily upon interaction with tubulin and MTs.

Altogether, we propose a model in which the PRR contributes to the multivalent organization of soluble tubulin dimers, whereas the MTBRs secure equilibrium anchoring on preformed MTs. Phosphorylation-induced changes in the local conformational properties of the PRR, together with increasingly unfavorable electrostatic interactions with tubulin CTTs, may compromise the ability of Tau to organize assembly-competent tubulin oligomers. On preformed MTs, these changes may instead redistribute the dynamic contacts involving the regions flanking the MTBRs while preserving substantial lattice association. Such a redistribution could favor alternative modes of Tau–tubulin or Tau–Tau interactions, potentially accounting for the additional concentration-dependent binding component observed for p-state 2. Although the direct link between MT dysfunction and the acquisition of aggregation competence remains to be established, our homogeneous site-specific phosphorylation approach provides a framework for dissecting the Tau phosphorylation code across additional disease-associated epitopes and post-translational modifications.

## Methods

### WT Tau purification

WT Tau 441 (hTau40, 2N4R) was expressed in *E. coli* BL21(DE3) using a pET-3d vector as previously described^1,24,25,51,52^. Briefly, cultures grown in LB medium (supplemented with 100 µg/mL ampicillin and 20 mM glucose) were induced with 0.75 mM IPTG for 2.5 h at 37 °C. Harvested cells were resuspended in 45 mM MES (pH 3.8) with 8 mM Triton X-100 and 1 mM DTT. After cell disruption using a French press, the lysate was clarified by heat denaturation followed by centrifugation (30,000 × g, 30 min). Tau was purified by cation-exchange chromatography (HiTrap SP-HP 5 mL, Cytiva) in 45 mM MES (pH 6.5) and eluted with 0.25 M NaCl . Finally, pooled fractions were dialyzed against water, verified by SDS-PAGE, and lyophilized for storage.

### Tubulin purification

The tubulin used in this study was isolated from the lamb brain through a previously described method involving ammonium sulfate fractionation and ion-exchange chromatography^1,25,51^. To ensure optimal activity and compatibility with the experiments, the tubulin was passed before use through a desalting column (G25, size: 25 x 1 cm) with a 20 mM sodium phosphate buffer, 1 mM TCEP, and 0.1 mM GTP at pH 6.5. The concentration of the purified tubulin was determined using a spectrophotometer at a wavelength of 275 nm, using a molecular extinction coefficient of 109,000 M^-1^.cm^-1^ established for tubulin in 6 M guanidine hydrochloride. Tubulin was purified from post-mortem lamb brains obtained as a commercial by-product from a licensed local slaughterhouse in France. No live animals were bred, housed, manipulated, or euthanized specifically for this study; therefore, institutional animal ethics committee approval and animal experimentation licenses were not required under French and European Union regulations (Directive 2010/63/EU).

### Purification of phosphorylated Tau AT8 variants

The Tau AT8 variant protein corresponds to a mutated form of Tau 2N4R isoform in which 16 Serine/Threonine were mutated into Alanine to prevent phosphorylation while keeping those from and around the AT8 phospho-epitope (S198, S202, T205, S208, and T212)^19,24^. The protein expression and purification were performed as described^24^.

### Spectrophotometric determination of Tau concentration

Lyophilized Tau variants (WT, p-state 0, p-state 1, and p-state 2) were reconstituted in 20 mM sodium phosphate buffer (pH 6.5) containing 1 mM TCEP and clarified by centrifugation (1,500 × g, 10 min). Protein concentrations were determined by UV–visible spectroscopy at 280 nm (ε280 = 7,700 M⁻¹ cm⁻¹) after light-scattering correction, as previously described^24^.

### Dynamic light scattering (DLS) aggregation assays

Dynamic Light Scattering (DLS) with Malvern Zetasizer Pro equipment was employed to investigate the size distribution of WT Tau, unphosphorylated variant p-state 0 and in its phosphorylated p-state 1 and p-state 2 forms in buffer containing 20 mM sodium phosphate buffer, 1 mM TCEP, pH 6.5. The solvent refractive index and viscosity were set to 1.33 and 1.002 mPa·s, respectively. Data were collected over time after incubation at 37°C (between 0 and 12 days) using the Hückel approximation, for triplicates with 150 runs per measurement. The diffusion coefficient (D) was calculated from the measured relaxation time (τ) using the following relationship: *τ* =1/(q²D), where q is the scattering vector.

### Tau-induced MTs formation

Tubulin was diluted to the desired concentration in a buffer containing 20 mM sodium phosphate, 1 mM TCEP, and 0.1 mM GTP at pH 6.5. Microtubule formation was monitored in a spectrophotometer by turbidimetry. To induce microtubule assembly, WT Tau or AT8 variants (p-state 0, 1, and 2) at 18 µM were added to 25 µM of tubulin solution and incubated at 37°C. The absorbance at 350 nm time course was recorded to quantify the change in turbidity, which is directly proportional to the amount of microtubule formation. To induce microtubule depolymerization, the samples were cooled to 10°C after the assembly phase. Experiments were performed in triplicate using different tubulin and Tau preparations. To exclude cold-insensitive tubulin aggregation from the quantification, reversible microtubule mass (Δ*A*350) was calculated for each condition by subtracting the minimum absorbance reached after depolymerization at 10 °C from the maximum absorbance plateau reached at 37 °C prior to cooling. For each independent preparation (n = 3), ΔA350 values were normalized to the corresponding internal WT Tau control (set at 100%) and reported as mean ± s.d.

### Sedimentation velocity AUC of tubulin ring formation

Sedimentation velocity experiments were performed at 40,000 rpm and 20 °C using a Beckman Optima AUC equipped with absorbance optics, using an AN60Ti rotor and 3-mm double-sector centerpieces. Absorbance signals at 275 nm as a function of the radial distance were collected during the run. The direct boundaries were modeled with a distribution of the Lamm equation solution C(S) by SEDFIT^53^. The partial specific volume was set to 0.736 mL/g for tubulin, 0.736 mL/g for WT Tau and 0.729 mL/g for Tau mutants with a solvent density of 1.0029 g/mL and viscosity of 1.002 mPa·s. The relative abundance of each species was determined from the C(S) distribution by peak integration. The total integrated area of all peaks was defined as 100%, and the abundance of each species was calculated as the percentage contribution of its integrated peak area to the total area. Because small Tau-induced oligomers (∼9 S) overlap with minor tubulin denaturation aggregates and larger assemblies can sediment beyond 50 S, tubulin recruitment across variants (Fig. 2b and Supplementary Fig. S3c) was quantified primarily from the disappearance of the tubulin dimer peak (5–6 S, % remaining dimer; complementary ≥ 9 S integrations are provided in Source Data). Measurements for p-state 1 at Tau/tubulin ratios of 0.78, 1.00, and 1.50 were performed in duplicate and are reported as mean ± s.d.

### Cryo-EM sample preparation and imaging Sample Preparation

Similar samples as for turbidimetry experiments and sedimentation velocity experiments were used to analyse the structure of the tubulin oligomers formed in presence of Tau. Microtubules (MTs) were formed by incubation at 37°C for 30-45 minutes of 25 µM of tubulin with 18 µM of the different Tau samples and tubulin rings were formed by incubation at 20° C of 10 µM of tubulin with 5 µM of the different Tau samples.

### Cryo-EM Grid Vitrification

Vitrification was performed on Vitrobot Mark IV (Thermo Fisher Scientific) using a standardized blotting procedure to ensure a thin vitreous ice layer (< 100 nm). Grids were first treated with a plasma glow discharge system GloCube (Quorum) to improve hydrophilicity. The treatment consisted of two consecutive 60-second cycles at a current of 30 mA. Briefly, a 2.5 µl droplet of the MT Tau mixture (WT Tau or variants at 18 µM and tubulin at 25 µM) was applied to the carbon face of the Lacey carbon grid (copper support, 300 mesh, Quantifoil) at 37°C (for MTs) or 20°C (for tubulin rings) and the grid was blotted (typically for 7-9 seconds or as required by sample density) and then rapidly plunged into liquid ethane to achieve vitrification.

### Cryo-electron microscopy imaging of Tau-MTs samples

Micrograph acquisitions of Tau-MTs complexes were taken on a 200 kV TEM Glacios 2 (Thermo Fisher Scientific) at a magnification of 100,000× (pixel size 0.12 nm) and at a defocus of -3.2 µm.

### Paclitaxel-stabilized MTs preparation

Tubulin was mixed with a 1.5-fold molar excess of paclitaxel and incubated at 37°C for 30 minutes in 20 mM sodium phosphate buffer, 1 mM TCEP, 8 mM MgCl_2_ and 0.1 mM GTP at pH 6.5^52^.

### Solution-state NMR analysis of Tau–MT interactions

The interaction of Tau with microtubules was investigated by solution-state NMR using the approach previously described by Sillen *et al.*^28^. Briefly, uniformly ^15^N-labelled Tau proteins (20 µM) were mixed with preassembled paclitaxel-stabilized microtubules (40 µM tubulin, corresponding to the concentration of tubulin dimers) in NMR buffer (25 mM NaH_2_PO_4_/Na_2_HPO_4_ pH 6.5, 25 mM NaCl, 0.4 mM DTT, 8 mM MgCl_2_, 0.1 mM GTP) containing 64.6 µM paclitaxel. Samples were equilibrated at 20° C prior to NMR acquisition. NMR spectra were acquired at 20° C on a 900 MHz spectrometer equipped with a triple-resonance cryogenic probe. Two-dimensional ^1^H–^15^N TROSY experiments were recorded for each Tau variant in the absence and presence of microtubules using identical acquisition parameters. Spectra were collected with 3072 complex points in the ^1^H dimension and 412 complex points in the ^15^N dimension, using spectral widths of 12.074 ppm and 25.00 ppm centered at 4.698 ppm (^1^H) and 118.00 ppm (^15^N), respectively. Each spectrum was acquired with 96 scans per increment, 16 dummy scans, and a recycle delay of 1 s.

Backbone resonance assignments were taken from our previous study and are available from the Biological Magnetic Resonance Data Bank (BMRB accession number 53407). Residue-specific intensity ratios (I/I₀) were calculated as the ratio of peak intensities measured in the presence (I) and absence (I₀) of paclitaxel-stabilized microtubules.

To facilitate visualization of local variations along the Tau sequence, intensity ratios were averaged over a nine-residue sliding window centered on residue *i* (residues *i* ± 4). The corresponding mean values and standard deviations, reflecting local residue-to-residue variability within the nine-residue window rather than independent experimental replicates were plotted as a function of the Tau sequence. Note that because the Tau-microtubule complex has a very high molecular weight, residues directly involved in microtubule binding experience strong transverse relaxation, leading to severe line broadening and partial or complete disappearance of their resonances. Consequently, decreases in TROSY (or HSQC) peak intensity reflect changes in the NMR response of Tau upon interaction with microtubules and may arise from increased transverse relaxation, conformational exchange, or changes in local dynamics.

### Estimation of free and MT-bound Tau populations under NMR conditions

Free and MT-bound Tau concentrations were estimated using the best-fit parameters from co-sedimentation assays at 5 µM tubulin (Fig. 3). The calculations assumed that the binding parameters remained unchanged at 40 µM tubulin. The one-site model was applied to all three variants. For p-state 2, the combined saturable and linear model was also evaluated.

For each model, the binding equation was solved together with the Tau mass balance to estimate the free and bound fractions, the molar ratio of bound Tau to total tubulin and the fractional occupancy of saturable sites. For p-state 2, the contributions of the saturable and linear terms were calculated separately. The equations and estimates are provided in Supplementary Note 1 and Supplementary Table 1.

### Co-sedimentation assays

To determine the binding affinities and stoichiometries of WT Tau and the engineered variants (unphosphorylated p-state 0, p-state 1, and p-state 2) for paclitaxel-stabilized microtubules, co-sedimentation assays were performed as previously described^51,52^. Paclitaxel-stabilized microtubules (5 µM tubulin, 7.5 µM paclitaxel) were prepared as described above and mixed with increasing concentrations of Tau (1.5 to 20 µM) at 20° C. Mixtures (150 µL) were layered onto a 150 µL 25% (v/v) glycerol cushion prepared in 20 mM sodium phosphate buffer (pH 6.5) containing 1 mM TCEP, 8 mM MgCl_2_, 7.5 µM paclitaxel, and 0.1 mM GTP (total volume 300 µL) to minimize non-specific interactions^2^, and centrifuged at 109,000 × *g* (50,000 rpm, Beckman TL-100 ultracentrifuge, TLA-100.2 rotor) for 20 min at 20 °C. After centrifugation, 100 µL of the supernatant fraction (containing unbound Tau and unpolymerized tubulin) was collected, and the washed pellet (containing microtubules and microtubule-bound Tau) was resuspended in 100 µL of 20 mM sodium phosphate buffer (pH 6.5) containing 1 mM TCEP. Equal volumes of supernatant and resuspended pellet fractions were resolved by 12% Bis-Tris precast SDS-PAGE and quantified by ImageJ densitometry, with tubulin bands serving as internal loading controls and accounting for the sample-to-resuspension volume ratio. Linearity of the densitometric quantification was verified by plotting the sum of Tau intensities in the pellet and supernatant against the total input Tau concentration. The molar binding ratio *B* was calculated as the concentration of microtubule-bound Tau in the pellet ([Tau]_bound_) divided by total tubulin dimer concentration (5 µM), and plotted as a function of the free Tau concentration measured in the supernatant (*x* = [Tau]_free_). Data for each Tau variant were compiled across three independent experiments.

To objectively characterize Tau–microtubule binding and evaluate deviations from simple saturation, the compiled binding isotherms of all four variants were fitted independently by unweighted nonlinear least-squares regression (trust-region reflective Levenberg–Marquardt optimization with non-negativity bounds, without modifying experimental points or fixing parameters arbitrarily) using four candidate binding models, where *x* = [Tau]_free_:

1. **Reference one-site binding model** (2 free parameters: *B*_max_, *K_D_*):

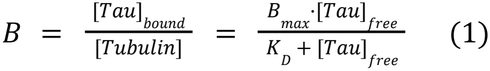

**2. Hill binding model** (3 free parameters: *B*_max_, *K*_0.5_, *n_H_*):

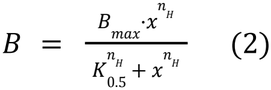

**3. Two-site binding model** (4 free parameters: *B*_1_, *K_D1_*, *B*_2_, *K_D2_*):

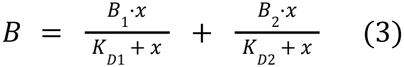

**4. Saturable binding plus linear component model** (3 free parameters: *B*_max_, *K_D_*, α):

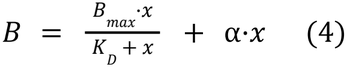

In these equations, *B*_max_ (or *B*_1_, *B*_2_) denotes the apparent maximal binding stoichiometry, *K_D_* (or *K_D1_*, *K_D2_*) the apparent equilibrium dissociation constant, *K*_0.5_ the apparent half-saturation free Tau concentration, *n_H_* the Hill coefficient, and α (M^−1^) an empirical proportionality constant capturing any additional concentration-dependent association regime. Parameter standard errors (s.e.) and the *K_D_*–*B*_max_ covariance/correlation matrix were obtained from the asymptotic variance–covariance matrix estimated via the inverse Jacobian at the least-squares optimum, and 95% confidence intervals (95% CI) were computed using the two-tailed Student’s *t*-distribution with *n* − *p* degrees of freedom (where *p* is the number of free parameters). Candidate models were compared objectively for each variant using the coefficient of determination (*R*^2^), residual sum of squares (RSS), visual inspection of residual distributions (*B*_obs_ − *B*_pred_), parameter identifiability and 95% CI width, *K_D_*–*B*_max_ parameter covariance, physical plausibility of fitted constants, nested extra sum-of-squares *F*-tests, and the small-sample corrected Akaike information criterion (AIC*_c_*):

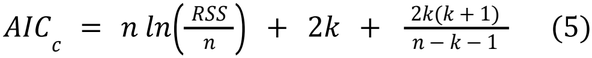

where *k* = *p* + 1 accounts for the fitted parameters plus the residual variance term. Because the Hill model failed to yield identifiable parameters for p-state 2 (*B*_max_ and the half-saturation concentration K_0.5_ diverged) and the four-parameter two-site model was degenerate for p-state 0 and p-state 1 or overparameterized for WT and p-state 2 (parameter s.e. > 100%), the one-site binding model was retained as the common reference model across all variants, complemented by the three-parameter saturable plus linear component model to specifically account for the statistically significant non-saturating component observed exclusively for p-state 2 (ΔAIC*_c_* = −5.65; extra sum-of-squares *F*-test, *F*(1,14) = 9.97, *p* = 0.0070). All nonlinear fits, confidence intervals, and model-selection metrics are provided in the accompanying Source Data.

### Computational modeling of Tau–tubulin interactions

To investigate sequence-specific intermolecular interactions between Tau and tubulin, coarse-grained mean-field interaction maps were computed with FINCHES^30^ using the CALVADOS 2 force field^31^, focusing on the intrinsically disordered, polyanionic C-terminal tails (CTTs) of tubulin. Because Tau–CTT recognition is predominantly driven by electrostatic interactions and both partners contain a low abundance of aromatic residues (∼1.8% in full-length 2N4R Tau and none in tubulin CTTs), CALVADOS 2 (which incorporates a refined Debye–Hückel treatment of electrostatics and sequence-specific stickiness parameters was selected over aromatic-focused force fields such as Mpipi-GG). Sequences were retrieved from UniProt for human 2N4R Tau (441 residues; UniProt: P10636-8), tubulin α-1B chain (451 residues; UniProt: P68363), and tubulin β-2B chain (445 residues; UniProt: Q9BVA1). Four Tau sequences were evaluated against both α-1B and β-2B tubulin: WT Tau, the unphosphorylated 16 S/T→A background variant (p-state 0), and glutamate phosphomimetic models of p-state 1 (S202E, T205E, T212E on the p-state 0 background) and p-state 2 (S198E, S202E, T205E, S208E, T212E on the p-state 0 background). Because glutamate carries a single negative charge (−1) rather than the −1.5 to −2 charge of *bona fide* phosphoserine and phosphothreonine residues under our experimental conditions (pH 6.5), these calculations represent a conservative estimate of phosphorylation-induced repulsion.

FINCHES calculates mean-field interaction scores (ε, where negative values indicate attractive interactions and positive values indicate repulsive interactions) over a 31-residue sliding window, yielding window centers spanning residues 16–426 for Tau, 16–436 for α-tubulin, and 16–430 for β-tubulin. Full-length pairwise maps were displayed on a uniform color scale capped at ±7.5 (Supplementary Figs. S9–S12). To resolve local remodeling at the Tau PRR–tubulin CTT interface (Fig. 5), submatrices spanning the Tau PRR (residues 151–243) against the C-terminal regions of α-tubulin (window centers 385–436, with α-CTT window centers ≥ 420 encompassing residues 438–451) and β-tubulin (window centers 380–430, with β-CTT window centers ≥ 413 encompassing residues 428–445) were extracted (Fig. 5a,b). Differential interaction maps (Δε = εvariant − εp-state 0; Fig. 5c) were obtained by residue-matched subtraction relative to p-state 0 on an identical positive repulsive scale (0 to +7). One-dimensional CTT interaction profiles along the Tau PRR (Fig. 5d) were computed by averaging ε across all CTT window centers (≥ 420 for α-CTT; ≥ 413 for β-CTT) at each Tau PRR residue position.

### Statistics and reproducibility

No statistical method was used to predetermine sample size. Experiments were not randomized, and investigators were not blinded to allocation during experiments and outcome assessment, as all measurements were performed in vitro using purified recombinant proteins and standardized biophysical assays. All replicate numbers and error metrics are stated in the corresponding figure legends and Source Data. Briefly, turbidimetry assays (Fig. 1b,c) were performed across n = 3 independent tubulin and Tau preparations (reported as mean ± s.d. of reversible ΔA350 normalized to the paired WT Tau control); DLS aggregation assays (Supplementary Fig. S2) were acquired as triplicate measurements (n = 3, 150 runs each; mean ± s.d.); co-sedimentation isotherms (Fig. 3, Supplementary Fig. S6) were compiled from n = 3 independent experiments per variant (WT, 8 points; p-state 0, 12 points; p-state 1, 11 points; p-state 2, 17 points; zero-free-Tau and high-concentration/super-stoichiometric archived points are transparently documented in Source Data); sedimentation velocity AUC titrations (Fig. 2, Supplementary Fig. S3) were recorded across multiple Tau/tubulin molar ratios (WT, n = 7; p-state 0, n = 5; p-state 1, n = 6; p-state 2, n = 4), with independent duplicate measurements (n = 2; mean ± s.d.) for p-state 1 at ratios of 0.78, 1.00, and 1.50; and cryo-EM micrographs (Figs. 1d, 2c, Supplementary Figs. S3b, S4) are representative of multiple grid fields acquired under each condition. Solution-state 1H–15N TROSY NMR spectra (Fig. 4, Supplementary Figs. S7–S8) were recorded once per variant in the absence and presence of paclitaxel-stabilized microtubules under identical acquisition parameters; error bars in Fig. 4a represent the local s.d. across a nine-residue sliding window (residue i ± 4), reflecting residue-to-residue variability rather than experimental replicate dispersion, and overlapped or noisy peaks excluded from curated I/I0 profiles are documented in Source Data. Nonlinear least-squares regression, asymptotic parameter standard errors, 95% confidence intervals (two-tailed Student’s t-distribution), AICc comparisons, nested extra sum-of-squares F-tests (Fig. 3e, Supplementary Fig. S6), and Spearman’s rank correlation (Fig. 3d; ρ = −1.000, n = 4 variants, one-sided P = 0.042, two-sided P = 0.083) were performed in Python (NumPy/SciPy) and independently verified in Microsoft Excel.

### Data visualization, software, and use of AI-assisted tools

All quantitative data analyses, nonlinear curve fittings, and statistical tests were performed in Python (NumPy and SciPy) and independently verified in Microsoft Excel (provided as Source Data). Data plots, schematics, and multi-panel figure layouts (Figs. 1–5 and Supplementary Figs. S6, S8, and S9–S12) were generated programmatically using Matplotlib directly from the underlying numerical datasets and unmodified experimental images. A large language model (Google Gemini) was used solely as an assistive tool to help write Python plotting and data-processing scripts, standardize figure layouts, and assist with language editing. No primary experimental data or microscopy images (cryo-EM micrographs, SDS-PAGE gels, and NMR spectra) were generated, altered, or enhanced using generative AI. All scripts, numerical outputs, statistical analyses, and final figures were thoroughly inspected and verified by the authors, who take full responsibility for the accuracy and integrity of all content.

## Acknowledgement

We acknowledge the ANR MAGNETAU project (ANR-21-CE29-0024) supported by the French Research Agency, the Amidex foundation of Aix Marseille University, and the LabEx DISTALZ (Development of Innovative Strategies for a Transdisciplinary approach to Alzheimer’s disease, ANR-11-LABX-01), the association Vaincre Alzheimer. We also thank Isabelle Landrieu for her role in the project. Financial support from the IR INFRANALYTICS FR2054 for conducting the research is gratefully acknowledged. Additional support was provided by the “Initiative d’Excellence” program from the French State (Grant “DYNAMO”, ANR-11-LABX-0011-01 and grant CACSICE, ANR-11-EQPX-0008). The authors are also grateful to the PINT platform facility available at the Institute of NeuroPhysiopathology, Aix-Marseille Université, CNRS. We thank the Cryo-EM facility at the AFMB (Marseille), member of the French Infrastructure for Integrated Structural Biology (FRISBI) supported by the French National Research Agency (ANR-10-INBS-0005), for assistance and access to the instrumentation.

## Competing Interests

The authors declare no competing interests.

## Author contributions

CL, CSN and PB designed the experiments. CSN designed the non-phosphorylated and p-state 1 and 2 Tau variants. CB produced these variants. DA prepared WT Tau. CL performed characterization and determination of concentration of the variants. DA and PB performed the AUC experiments. PB analysed the AUC data. CL performed the DLS experiments and analysed the data. CL and DP performed the Cryo-EM experiments. CL and PB performed the co-sedimentation binding assay and analysed the data. CSN and F-XC performed the NMR experiments and CSN, FXC and EB analysed the data. CL performed the computational modeling (FINCHES/CALVADOS 2) and analyzed the interaction maps. VB coordinated the project and secured funding (ANR MAGNETAU). CL, PB, CSN and VB participated in the scientific discussions. CL, CSN and PB wrote the manuscript. All authors reviewed the manuscript.

## Additional information

Correspondence and requests for materials should be addressed to Cynthia Lohberger or Caroline Smet-Nocca.

## Supplementary Information is available for this paper

Additional details on several aspects of this work, including supplementary figures and further discussion, are available in the supplementary information section.

## Data availability

Backbone NMR resonance assignments for the unphosphorylated Tau p-state 0 variant used in this study are available in the Biological Magnetic Resonance Data Bank (BMRB) under accession code 53407 (ref. 24). Raw and processed 1H–15N TROSY NMR spectra of p-state 0, p-state 1, and p-state 2 in the absence and presence of paclitaxel-stabilized microtubules have been deposited in the BMRB/BMRbig repository under accession code bmrbig167. Reference protein sequences used for computational modeling were retrieved from UniProt under accession codes P10636-8 (human 2N4R Tau), P68363 (tubulin α-1B chain), and Q9BVA1 (tubulin β-2B chain). All numerical datasets underlying Figs. 1–5, Supplementary Figs. S2–S12, and Supplementary Table 1 (including raw turbidimetry kinetics, AUC c(s) distributions, co-sedimentation densitometry tables and multi-model fits, raw Bruker NMR peak lists, and FINCHES interaction matrices) are provided in the accompanying Source Data file. Source data are provided with this paper.

## Code availability

Coarse-grained interaction maps were computed using the publicly available FINCHES-online platform with the CALVADOS 2 force field (https://www.finches-online.com; refs. 30, 31). Sedimentation velocity AUC boundaries were analyzed using SEDFIT (ref. 53), and SDS-PAGE densitometry was performed using ImageJ. Custom Python scripts (using standard open-source NumPy, SciPy, and Matplotlib libraries) used for nonlinear binding-model fitting, model selection, NMR sliding-window processing, and figure generation reproduce the live formulas provided in the Source Data workbook and are available from the corresponding authors upon request.

---

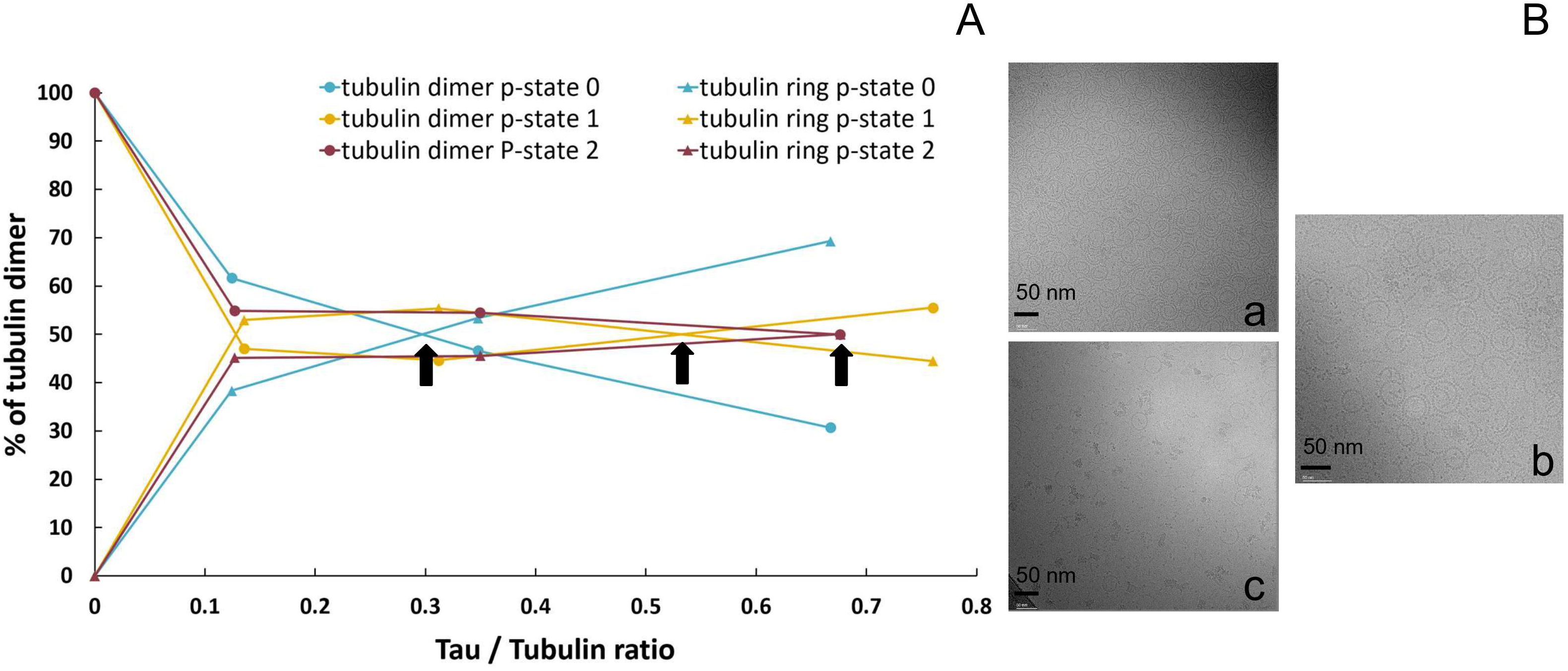

## Notes

### Competing Interest Statement

The authors have declared no competing interest.

## References

1. De Bessa, T. et al. Tau Interaction with Tubulin and Microtubules: From Purified Proteins to Cells. in Tau Protein (ed. Smet-Nocca, C.) vol. 1523 61–85 (Springer New York, New York, NY, 2017).

2. Butner, K. A. & Kirschner, M. W. Tau protein binds to microtubules through a flexible array of distributed weak sites. J. Cell Biol. 115, 717–730 (1991).

3. Biernat, J., Gustke, N., Drewes, G., Mandelkow, E.-. & Mandelkow, E. Phosphorylation of Ser262 strongly reduces binding of tau to microtubules: Distinction between PHF-like immunoreactivity and microtubule binding. Neuron 11, 153–163 (1993).

4. Mandelkow, E. M., Mandelkow, E. & Milligan, R. A. Microtubule dynamics and microtubule caps: a time-resolved cryo-electron microscopy study. J. Cell Biol. 114, 977–991 (1991).

5. Drummond, E. et al. Phosphorylated tau interactome in the human Alzheimer’s disease brain. Brain 143, 2803–2817 (2020).

6. Steinhilb, M. L., Dias-Santagata, D., Fulga, T. A., Felch, D. L. & Feany, M. B. Tau Phosphorylation Sites Work in Concert to Promote Neurotoxicity In Vivo. Mol. Biol. Cell 18, 5060–5068 (2007).

7. Nishimura, I., Yang, Y. & Lu, B. PAR-1 Kinase Plays an Initiator Role in a Temporally Ordered Phosphorylation Process that Confers Tau Toxicity in Drosophila. Cell 116, 671–682 (2004).

8. Ittner, A. et al. Site-specific phosphorylation of tau inhibits amyloid-β toxicity in Alzheimer’s mice. Science 354, 904–908 (2016).

9. Stefanoska, K. et al. Alzheimer’s disease: Ablating single master site abolishes tau hyperphosphorylation. Sci. Adv. 8, eabl8809 (2022).

10. Braak, H., Alafuzoff, I., Arzberger, T., Kretzschmar, H. & Del Tredici, K. Staging of Alzheimer disease-associated neurofibrillary pathology using paraffin sections and immunocytochemistry. Acta Neuropathol. (Berl.) 112, 389–404 (2006).

11. Yu, Y. et al. Developmental regulation of tau phosphorylation, tau kinases, and tau phosphatases. J. Neurochem. 108, 1480–1494 (2009).

12. Goedert, M. et al. The abnormal phosphorylation of tau protein at Ser-202 in Alzheimer disease recapitulates phosphorylation during development. Proc. Natl. Acad. Sci. 90, 5066–5070 (1993).

13. Hefti, M. M. et al. Tau Phosphorylation and Aggregation in the Developing Human Brain. J. Neuropathol. Exp. Neurol. 78, 930–938 (2019).

14. Arendt, T. et al. Reversible Paired Helical Filament-Like Phosphorylation of Tau Is an Adaptive Process Associated with Neuronal Plasticity in Hibernating Animals. J. Neurosci. 23, 6972–6981 (2003).

15. Bretteville, A. et al. Hypothermia-induced hyperphosphorylation: a new model to study tau kinase inhibitors. Sci. Rep. 2, 480 (2012).

16. Gratuze, M. et al. Tau hyperphosphorylation in the brain of ob/ob mice is due to hypothermia: Importance of thermoregulation in linking diabetes and Alzheimer’s disease. Neurobiol. Dis. 98, 1–8 (2017).

17. Malia, T. J. et al. Epitope mapping and structural basis for the recognition of phosphorylated tau by the anti-tau antibody AT8. Proteins Struct. Funct. Bioinforma. 84, 427–434 (2016).

18. Gandhi, N. S., et al. A Phosphorylation-Induced Turn Defines the Alzheimer’s Disease AT8 Antibody Epitope on the Tau Protein. Angew. Chem. Int. Ed. 54, 6819–6823 (2015).

19. Despres, C. et al. Identification of the Tau phosphorylation pattern that drives its aggregation. Proc. Natl. Acad. Sci. 114, 9080–9085 (2017).

20. Liu, H. et al. Uncovering the Effect of pS202/pT205/pS208 Triple Phosphorylations on the Conformational Features of the Key Fragment G192–T212 of Tau Protein. ACS Chem. Neurosci. 12, 1039–1048 (2021).

21. Despres, C. et al. Major Differences between the Self-Assembly and Seeding Behavior of Heparin-Induced and in Vitro Phosphorylated Tau and Their Modulation by Potential Inhibitors. ACS Chem. Biol. 14, 1363–1379 (2019).

22. Xia, Y. et al. Tau Ser208 phosphorylation promotes aggregation and reveals neuropathologic diversity in Alzheimer’s disease and other tauopathies. Acta Neuropathol. Commun. 8, 88 (2020).

23. Beaudet, D., Berger, C. L. & Hendricks, A. G. Tau hyperphosphorylation impairs cooperative binding to microtubules and perturbs organelle trafficking in neurons. Preprint at 10.7554/eLife.110011.1 (2026).

24. Lohberger, C. et al. Combining experiments and simulations to study the impact of multiple phosphorylations at the AT8 epitope of the Tau protein. FEBS Lett. 1873-3468.70508 (2026) doi:10.1002/1873-3468.70508.

25. Devred, F. et al. Tau Induces Ring and Microtubule Formation from αβ-Tubulin Dimers under Nonassembly Conditions. Biochemistry 43, 10520–10531 (2004).

26. Kutter, S., Eichner, T., Deaconescu, A. M. & Kern, D. Regulation of Microtubule Assembly by Tau and not by Pin1. J. Mol. Biol. 428, 1742–1759 (2016).

27. Gigant, B. et al. Mechanism of Tau-Promoted Microtubule Assembly As Probed by NMR Spectroscopy. J. Am. Chem. Soc. 136, 12615–12623 (2014).

28. Sillen, A. et al. NMR Investigation of the Interaction between the Neuronal Protein Tau and the Microtubules. Biochemistry 46, 3055–3064 (2007).

29. Kadavath, H. et al. Tau stabilizes microtubules by binding at the interface between tubulin heterodimers. Proc. Natl. Acad. Sci. 112, 7501–7506 (2015).

30. Ginell, G. M. et al. Sequence-based prediction of intermolecular interactions driven by disordered regions. Science 388, eadq8381 (2025).

31. Tesei, G. & Lindorff-Larsen, K. Improved predictions of phase behaviour of intrinsically disordered proteins by tuning the interaction range. Open Res. Eur. 2, 94 (2023).

32. Marien, J., Prévost, C. & Sacquin-Mora, S. It Takes Tau to Tango: Investigating the Fuzzy Interaction between the R2-Repeat Domain and Tubulin C-Terminal Tails. Biochemistry 62, 2492–2502 (2023).

33. Lasorsa, A. et al. Magnetic resonance investigation of conformational responses of tau protein to specific phosphorylation. Biophys. Chem. 305, 107155 (2024).

34. Kohl, P. A. et al. Complexes of tubulin oligomers and tau form a viscoelastic intervening network cross-bridging microtubules into bundles. Nat. Commun. 15, 2362 (2024).

35. Ammar Khodja, L., Campanacci, V., Lippens, G. & Gigant, B. The structure of a Tau fragment bound to tubulin prompts new hypotheses on Tau mechanism and oligomerization. PNAS Nexus 3, pgae487 (2024).

36. Ayukawa, R. et al. GTP-dependent formation of straight tubulin oligomers leads to microtubule nucleation. J. Cell Biol. 220, e202007033 (2021).

37. Marien, J., Prévost, C. & Sacquin-Mora, S. Across (Conformational) Space and (Relaxation) Time: Using Coarse-Grain Simulations to Probe the Intra- and Interdomain Dynamics of the Tau Protein. J. Phys. Chem. B 129, 12146–12158 (2025).

38. Luo, Y. et al. Direct observation of dynamic protein interactions involving human microtubules using solid-state NMR spectroscopy. Nat. Commun. 11, 18 (2020).

39. Fan, Y. et al. PhosphorylationAlters Long-Range Intramolecular Interactionsin Tau. J. Phys. Chem. B 130, 12619–12635 (2026).

40. Mukrasch, M. D. et al. The ‘jaws’ of the tau-microtubule interaction. J. Biol. Chem. 282, 12230–9 (2007).

41. McKibben, K. M. & Rhoades, E. Independent tubulin binding and polymerization by the proline-rich region of Tau is regulated by Tau’s N-terminal domain. J. Biol. Chem. 294, 19381–19394 (2019).

42. Acosta, K. et al. Structural insights into the role of the proline rich region in tau function. Structure 33, 465–474.e8 (2025).

43. Rauh, A. S., Hedemark, G. S., Tesei, G. & Lindorff-Larsen, K. A coarse-grained model for simulations of phosphorylated disordered proteins. Biophys. J. 125, 396–405 (2026).

44. Fan, X. et al. A pathological phosphorylation pattern enhances tau cooperativity on microtubules and facilitates tau filament assembly. *Commun*. Biol. 9, 1408 (2026).

45. Naseri, N. N. et al. Tau aggregation results in an impaired ability to counteract microtubule destabilization via specific combinatorial tau phosphorylation patterns. Preprint at 10.1101/2025.08.09.669485 (2025).

46. Gigant, B., Ammar Khodja, L., Campanacci, V. & Lippens, G. A coherent structural picture of the interaction of Tau with tubulin provides a link to its aggregation. J. Biol. Chem. 302, 113086 (2026).

47. Siahaan, V. et al. Microtubule lattice spacing governs cohesive envelope formation of tau family proteins. Nat. Chem. Biol. 18, 1224–1235 (2022).

48. El Hajjar, L., et al. Regulation of Glycogen Synthase Kinase-3β by Phosphorylation and O-β-Linked N-Acetylglucosaminylation: Implications on Tau Protein Phosphorylation. Biochemistry 63, 1513–1533 (2024).

49. El Hajjar, L. et al. Phosphorylation of Tau Protein by CDK2/cyclin A and GSK3β Recombinant Kinases: Analysis of Phosphorylation Patterns by Nuclear Magnetic Resonance Spectroscopy. in Tau Protein (ed. Smet-Nocca, C.) vol. 2754 271–306 (Springer US, New York, NY, 2024).

50. El Hajjar, L., et al. Effect of PHF-1 hyperphosphorylation on the seeding activity of C-terminal Tau fragments. Sci. Rep. 15, 9975 (2025).

51. Martinho, M. et al. Two Tau binding sites on tubulin revealed by thiol-disulfide exchanges. Sci. Rep. 8, 13846 (2018).

52. Martinho, M. et al. Structural Flexibility of Tau in Its Interaction with Microtubules as Viewed by Site-Directed Spin Labeling EPR Spectroscopy. in Tau Protein (ed. Smet-Nocca, C.) vol. 2754 55–75 (Springer US, New York, NY, 2024).

53. Schuck, P., Perugini, M. A., Gonzales, N. R., Howlett, G. J. & Schubert, D. Size-Distribution Analysis of Proteins by Analytical Ultracentrifugation: Strategies and Application to Model Systems. Biophys. J. 82, 1096–1111 (2002).

