## Supplementary_Information for "Progressive AT8 phosphorylation remodels Tau–tubulin interactions and impairs microtubule assembly"

[†] **Corresponding authors:** cynthia.lohberger@univ-amu.fr, caroline.smet-nocca@univ-lille.fr


#### Contents



| Item | Description | Page |
| --- | --- | --- |
| **Supplementary Figure 1** | Amino acid sequence (hTau40) and SDS-PAGE analysis of engineered Tau variants | 2 |
| **Supplementary Figure 2** | Time course measurement of the hydrodynamic radius (Rh) of Tau variants at 37 °C | 3 |
| **Supplementary Figure 3** | Comparison of WT Tau and unphosphorylated p-state 0 in tubulin ring assembly at 20 °C | 4 |
| **Supplementary Figure 4** | Cryo-EM characterization of tubulin assemblies induced by Tau phosphorylation states at 20 °C | 5 |
| **Supplementary Figure 5** | SDS-PAGE analysis of Tau–microtubule co-sedimentation assays | 6 |
| **Supplementary Figure 6** | Multi-model binding analysis, residual diagnostics, and concentration-matched comparison of Tau co-sedimentation | 7 |
| **Supplementary Figure 7** | Full 1H–15N TROSY NMR spectra of Tau variants in the absence and presence of paclitaxel-stabilized microtubules | 8 |
| **Supplementary Figure 8** | Unaveraged residue-specific NMR intensity ratios (I/I0) of Tau variants bound to microtubules | 9 |
| **Supplementary Figure 9** | Comparison of FINCHES/CALVADOS 2 interaction landscapes for WT Tau and p-state 0 with α- and β-tubulin | 10 |
| **Supplementary Figure 10** | Comparative FINCHES/CALVADOS 2 interaction landscapes of p-state 0 and p-state 1 with α- and β-tubulin | 11 |
| **Supplementary Figure 11** | Comparative FINCHES/CALVADOS 2 interaction landscapes of p-state 0 and p-state 2 with α- and β-tubulin | 12 |
| **Supplementary Figure 12** | Comparative FINCHES/CALVADOS 2 interaction landscapes of p-state 1 and p-state 2 with α- and β-tubulin | 13 |
| **Supplementary Note 1** | Estimation of Tau binding under NMR conditions (Equations 1–10) | 14 |
| **Supplementary Table 1** | Predicted Tau binding under NMR conditions (20 µM Tau / 40 µM tubulin) | 15 |

**a**

```
1   MAEPRQEFEV MEDHAGTYGL GDRKDQGGYT MHQDQEGDTD AGLKEAPLQA PTEDGSEEPG   60
61  SETSDAKSAP TAEDVTAPLV DEGAPGKQAA AQPHTEIPEG TTAEEAGIGD TPSLEDEAAG  120
121 HVTQARMVSK SKDGTGSDDK KAKGADGKTK IAAPRGAAPP GQKGQANATR IPAKAPPAPK  180
181 APPSSGEPPK AGDRSGYSAP GSPGTPGSRS RTPSLPAPPT REPKKVAVVR APPKAPSSAK  240
241 SRLQTAPVPM PDLKNVKSKI GATENLKHQP GGGKVQIINK KLDLSNVQAK CGSKDNIKHV  300
301 PGGGSVQIVY KPVDLSKVTS KCGSLGNIHH KPGGGQVEVK SEKLDFKDRV QSKIGALDNI  360
361 THVPGGGNKK IETHKLTFRE NAKAKTDHGA EIVYKAPVVS GDTAPRHLSN VSSTGSIDMV  420
421 DAPQLATLAD EVSASLAKQG L
```

**Supplementary Figure 1a. Amino acid sequence of the longest human Tau isoform (hTau40).** Serine and threonine residues mutated to alanine to generate the non-phosphorylatable Tau variant are shown in blue. Residues phosphorylated following incubation with recombinant CDK2/cyclin A (p-state 1: pS202, pT205 and pT212) are highlighted in yellow gold. Additional residues phosphorylated after subsequent incubation with GSK3β (p-state 2: pS198 and pS208, in addition to pS202, pT205 and pT212) are highlighted in plum.

**b**

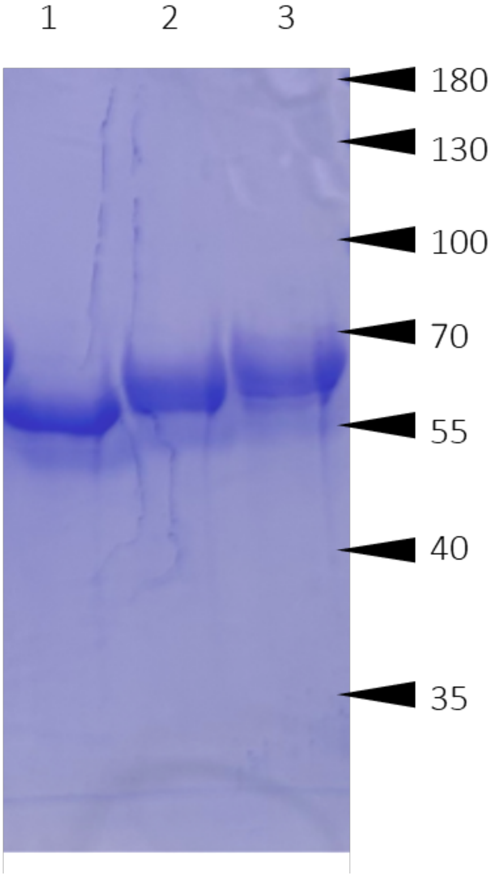


**Supplementary Figure 1b. SDS-PAGE analysis of recombinant Tau variants in their different phosphorylation states.** Unphosphorylated p-state 0 (lane 1), p-state 1 (lane 2), and p-state 2 (lane 3) Tau variants were visualized by Coomassie Blue staining. Molecular weight markers (kDa) are indicated on the right.

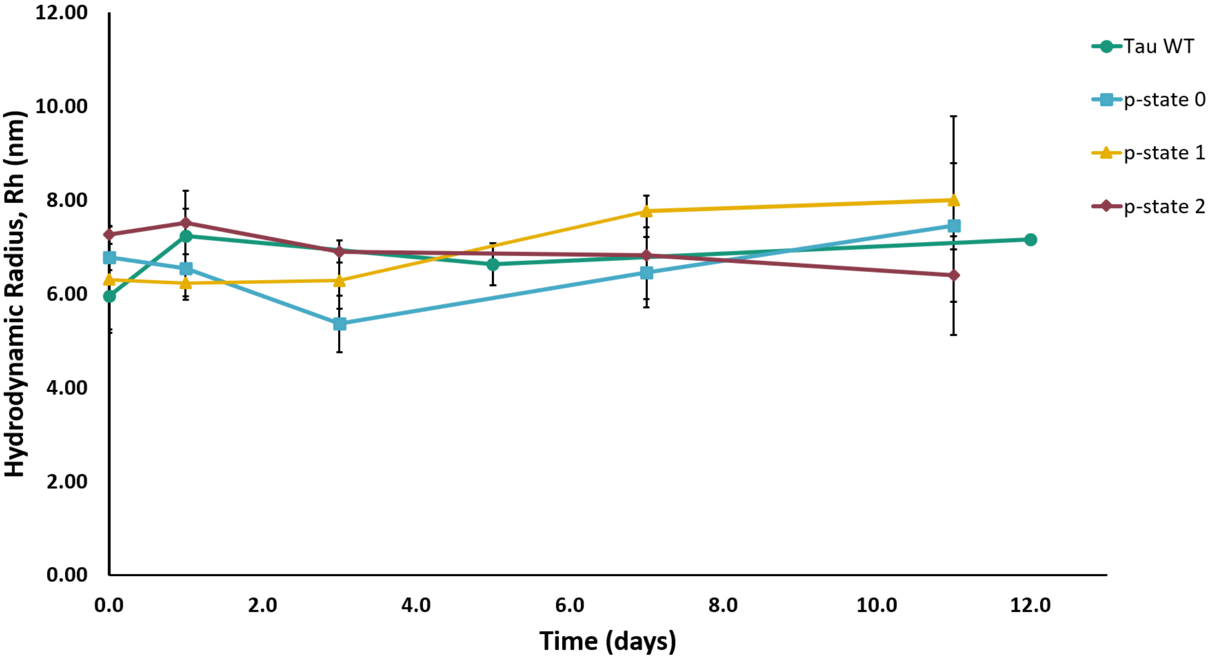


**Supplementary Figure 2. Time course measurement of the hydrodynamic radius ($R_h$) of the different Tau samples at 37 °C.** 40 µM of WT Tau (bluish green line), 34 µM of p-state 0 (sky blue line), 32 µM of p-state 1 (yellow gold line) and 19 µM of p-state 2 (plum line) were incubated at 37 °C and their $R_h$ values were measured by DLS at 20 °C. Data points and error bars represent the mean ± s.d. of triplicate measurements ($n = 3$), each consisting of 150 runs. Dynamic light scattering (DLS) measurements showed that WT Tau initially exhibited a hydrodynamic radius of 5.96 ± 0.72 nm, in agreement with our previous study[24] and those found in the literature[54]. Although a minor population of larger species (4%, $R_h$ = 644 nm) appeared after 24 h of incubation at 37 °C, the predominant population remained unchanged over 12 days.

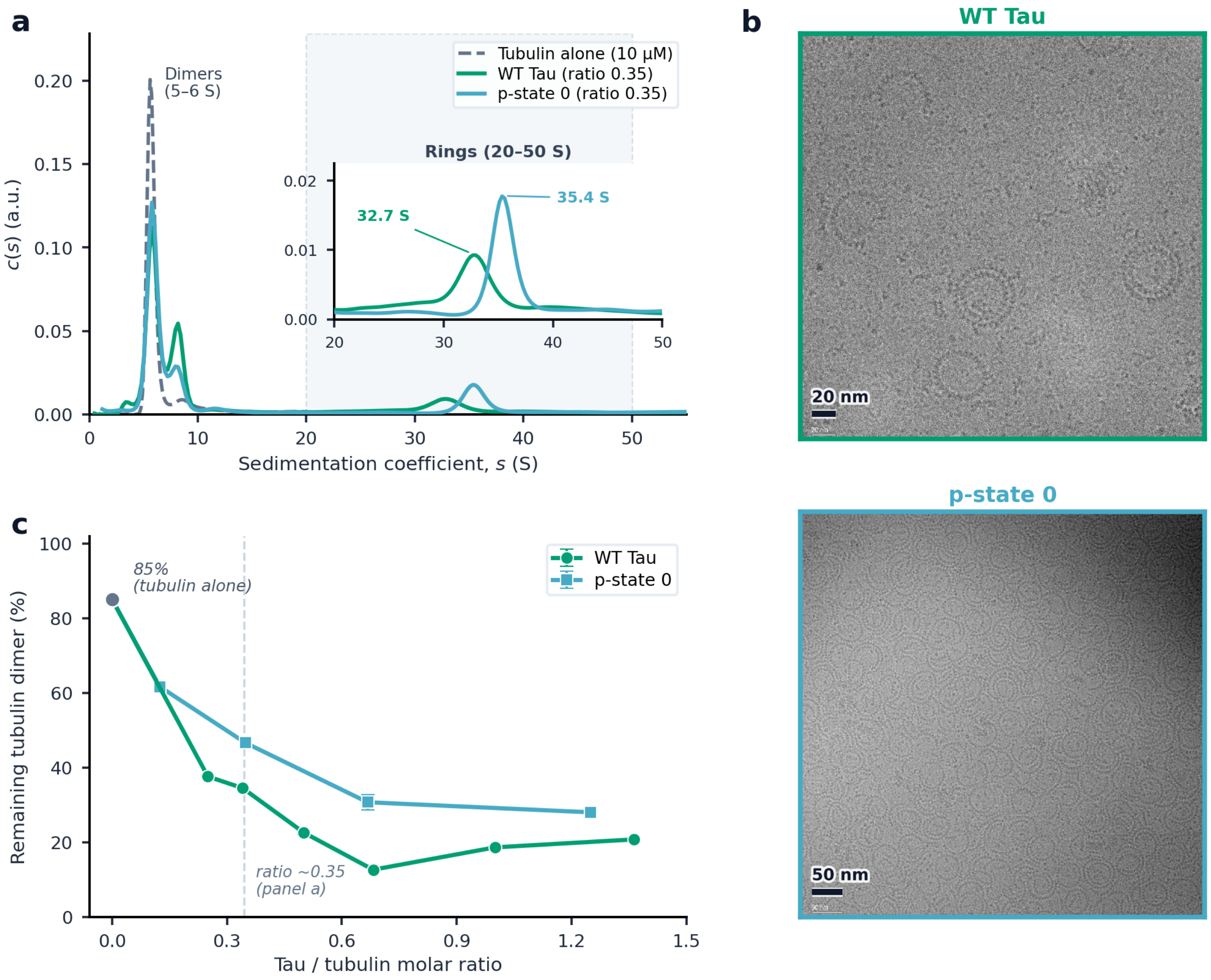



**Supplementary Figure 3. Comparison of WT Tau and unphosphorylated p-state 0 in tubulin ring assembly at 20 °C.** **a**, Sedimentation coefficient distributions $c(s)$ recorded at 20 °C by analytical ultracentrifugation for tubulin alone (10 µM; dashed grey, analyzed over 0.8–20.1 S) and in the presence of WT Tau (bluish green) or unphosphorylated p-state 0 (sky blue) at a matched Tau/tubulin molar ratio of ~0.35. The inset magnifies the 20–50 S tubulin ring region, showing comparable ring peaks at 32.7 S (WT Tau) and 35.4 S (p-state 0). **b**, Representative cryo-EM micrographs recorded at 20 °C showing abundant tubulin rings formed by 10 µM tubulin in the presence of 5 µM WT Tau (top) or unphosphorylated p-state 0 (bottom). Scale bars, 20 nm (WT Tau) and 50 nm (p-state 0). **c**, Remaining tubulin dimer fraction, expressed as a percentage of total sedimenting tubulin and determined by integration of the 5–6 S peak, plotted as a function of the Tau/tubulin molar ratio for WT Tau (bluish green circles) and p-state 0 (sky blue squares), starting at 85% free dimer for tubulin alone at molar ratio 0. The vertical dashed line indicates the ~0.35 molar ratio shown in **a**.

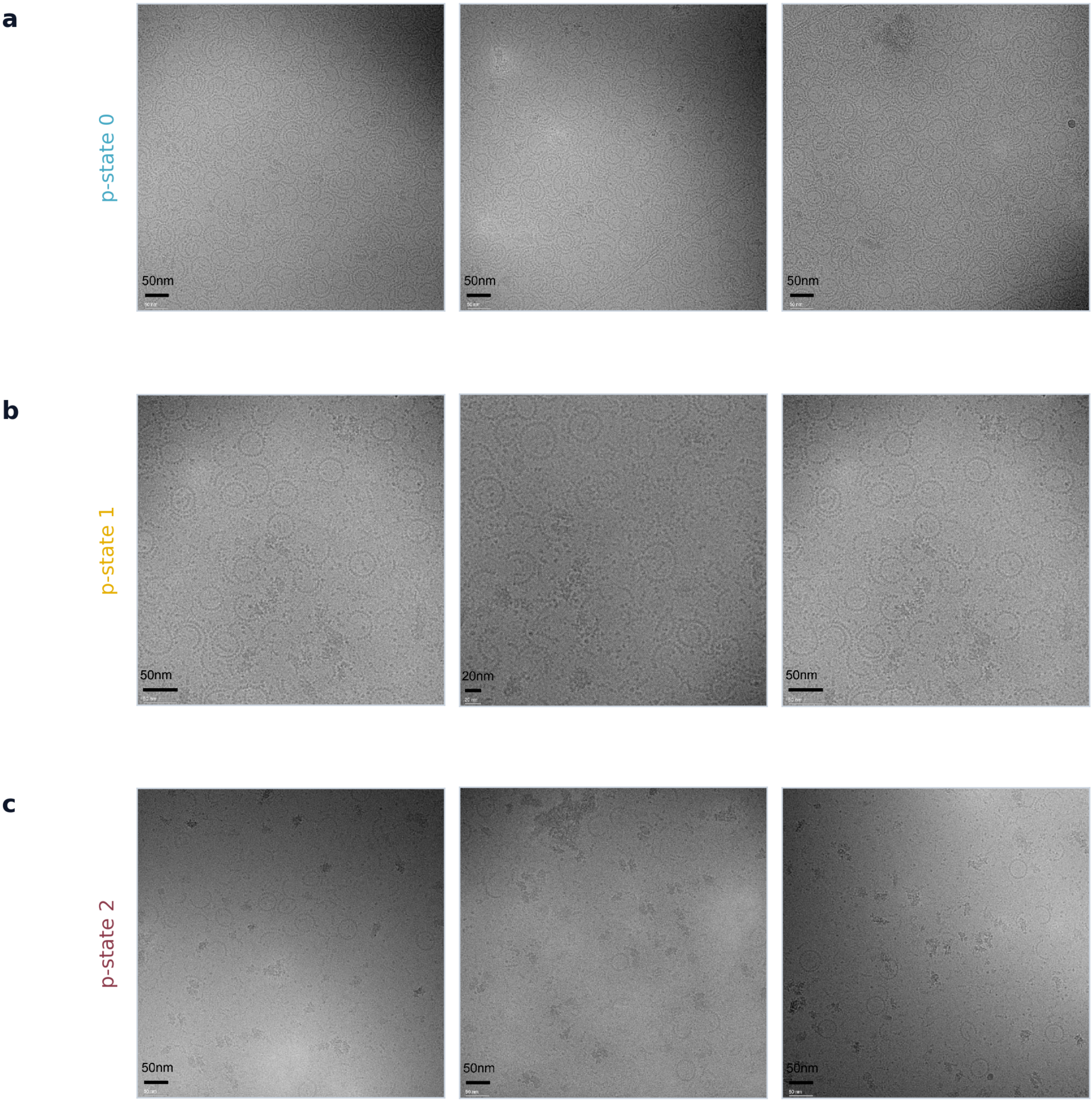


**Supplementary Figure 4. Cryo-EM characterization of tubulin assemblies induced by different Tau phosphorylation states at 20 °C.** Cryo-electron microscopy (cryo-EM) micrographs of 5 µM Tau variants incubated with 10 µM tubulin at 20 °C. **a**, In p-state 0 (unphosphorylated variant), a high density of tubulin ring structures is clearly visible across all grid fields. **b**, In p-state 1, the intermediate phosphorylation state shows a noticeable decrease in the abundance of tubulin rings. **c**, In p-state 2, higher levels of Tau phosphorylation drastically reduce ring formation across all observed grid squares, shifting the equilibrium toward the prominent formation of amorphous aggregates. Scale bars are indicated in the respective panels (50 nm or 20 nm).

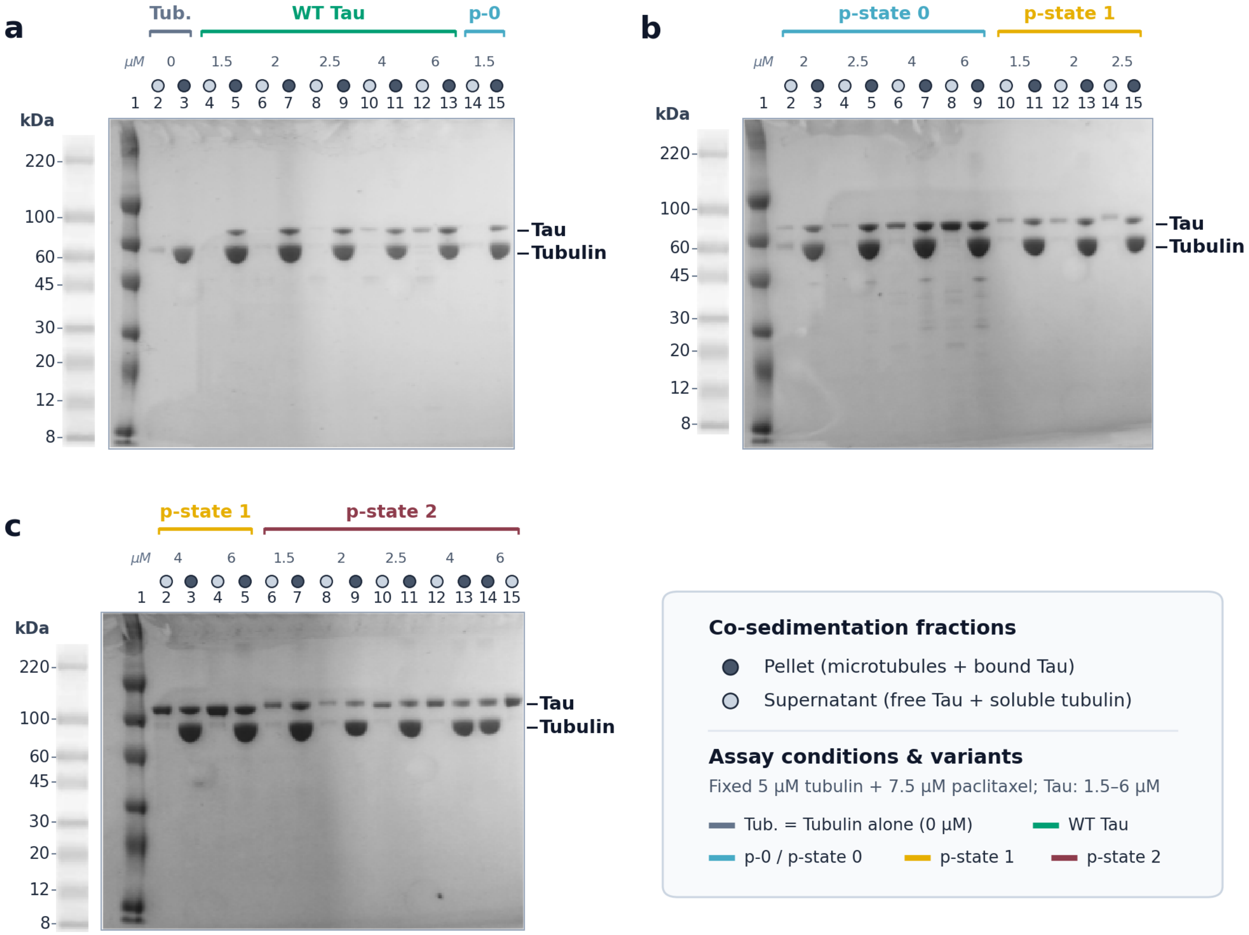



**Supplementary Figure 5. SDS-PAGE analysis of the Tau–microtubule interaction.** A fixed concentration of tubulin (5 μM) and paclitaxel (7.5 μM) was incubated with increasing Tau concentrations and ultracentrifuged (see Methods); supernatant fractions (light grey dots) and pellet fractions (dark grey dots) were collected and resolved by SDS-PAGE (molecular weight markers in lane 1). For each condition, supernatant and pellet fractions were loaded sequentially (even and odd lanes, respectively), except for p-state 2 at 6 μM (**c**, lanes 14–15), where the loading order was inverted (lane 14, pellet; lane 15, supernatant). Tubulin alone: **a**, lanes 2–3. WT Tau: 1.5 μM (**a**, lanes 4–5), 2 μM (**a**, lanes 6–7), 2.5 μM (**a**, lanes 8–9), 4 μM (**a**, lanes 10–11), and 6 μM (**a**, lanes 12–13). Unphosphorylated p-state 0: 1.5 μM (**a**, lanes 14–15), 2 μM (**b**, lanes 2–3), 2.5 μM (**b**, lanes 4–5), 4 μM (**b**, lanes 6–7), and 6 μM (**b**, lanes 8–9). p-state 1: 1.5 μM (**b**, lanes 10–11), 2 μM (**b**, lanes 12–13), 2.5 μM (**b**, lanes 14–15), 4 μM (**c**, lanes 2–3), and 6 μM (**c**, lanes 4–5). p-state 2: 1.5 μM (**c**, lanes 6–7), 2 μM (**c**, lanes 8–9), 2.5 μM (**c**, lanes 10–11), 4 μM (**c**, lanes 12–13), and 6 μM (**c**, lanes 14–15; pellet in lane 14, supernatant in lane 15).

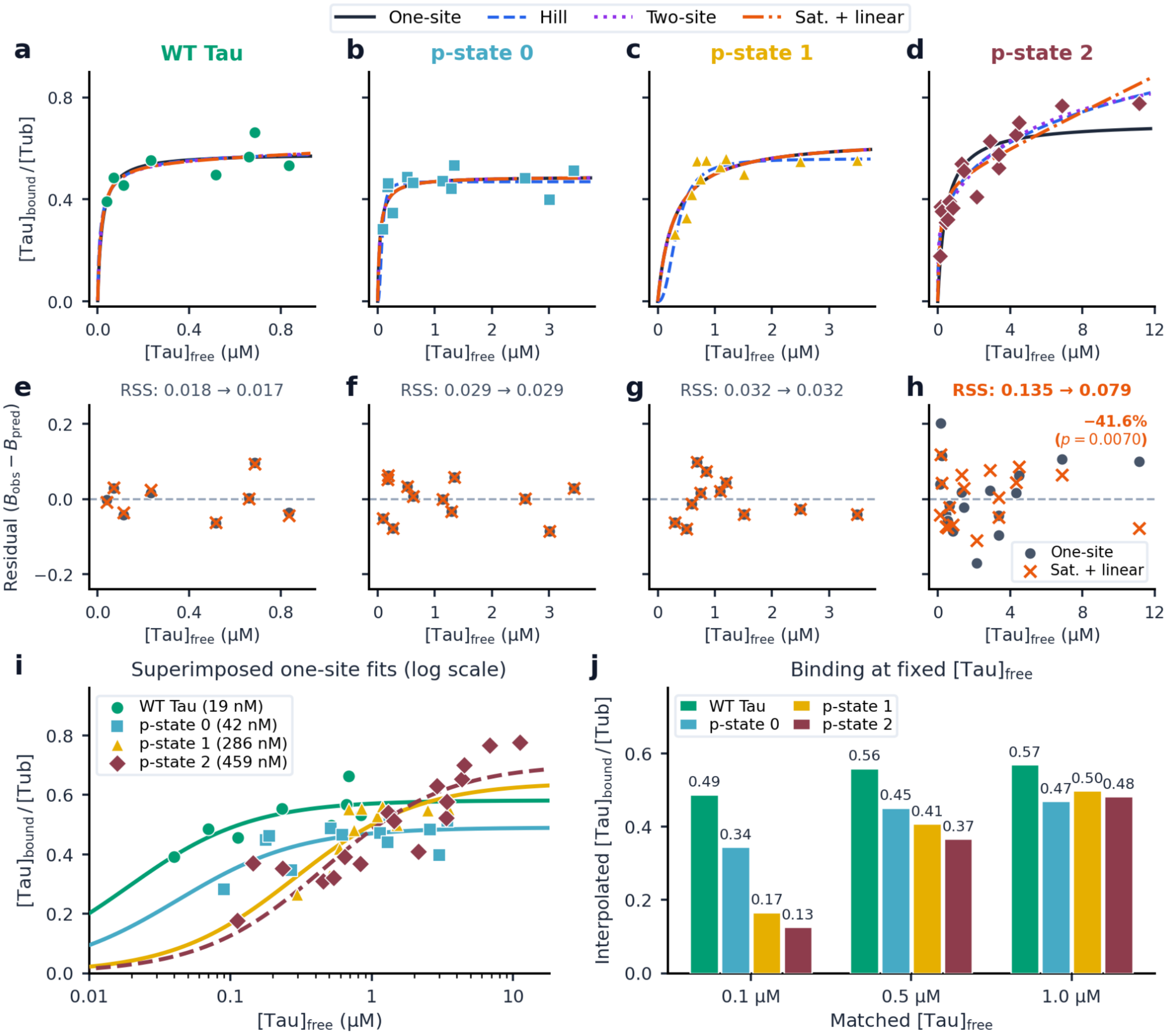



**Supplementary Figure 6. Multi-model binding analysis, residual diagnostics, and concentration-matched comparison of Tau co-sedimentation with paclitaxel-stabilized microtubules.** **a–d**, Linear-scale co-sedimentation binding isotherms for WT Tau (**a**), p-state 0 (**b**), p-state 1 (**c**), and p-state 2 (**d**), fitted independently with four models: one-site binding (solid dark line), Hill binding (dashed blue line), two-site binding (dotted purple line), and saturable plus linear component (dash-dotted orange line). **e–h**, Corresponding residual plots ($B_{\mathbf{obs}} - B_{\mathbf{pred}}$) comparing the reference one-site fit (dark grey circles) and the saturable plus linear component model (orange crosses) for WT (**e**), p-state 0 (**f**), p-state 1 (**g**), and p-state 2 (**h**), with residual sums of squares (RSS) indicated for each variant. Only p-state 2 displays a statistically significant reduction in RSS upon addition of the linear term (−41.6%, $F(1,14) = 9.97$, $p = 0.0070$). **i**, Superimposed reference one-site binding isotherms for all four variants plotted on a common logarithmic $[\text{Tau}]_{\mathbf{free}}$ axis. **j**, Interpolated molar binding ratios ($[\text{Tau}]_{\mathbf{bound}}/[\text{Tubulin}]$) derived from the reference one-site fits at matched free Tau concentrations (0.1, 0.5, and 1.0 µM).

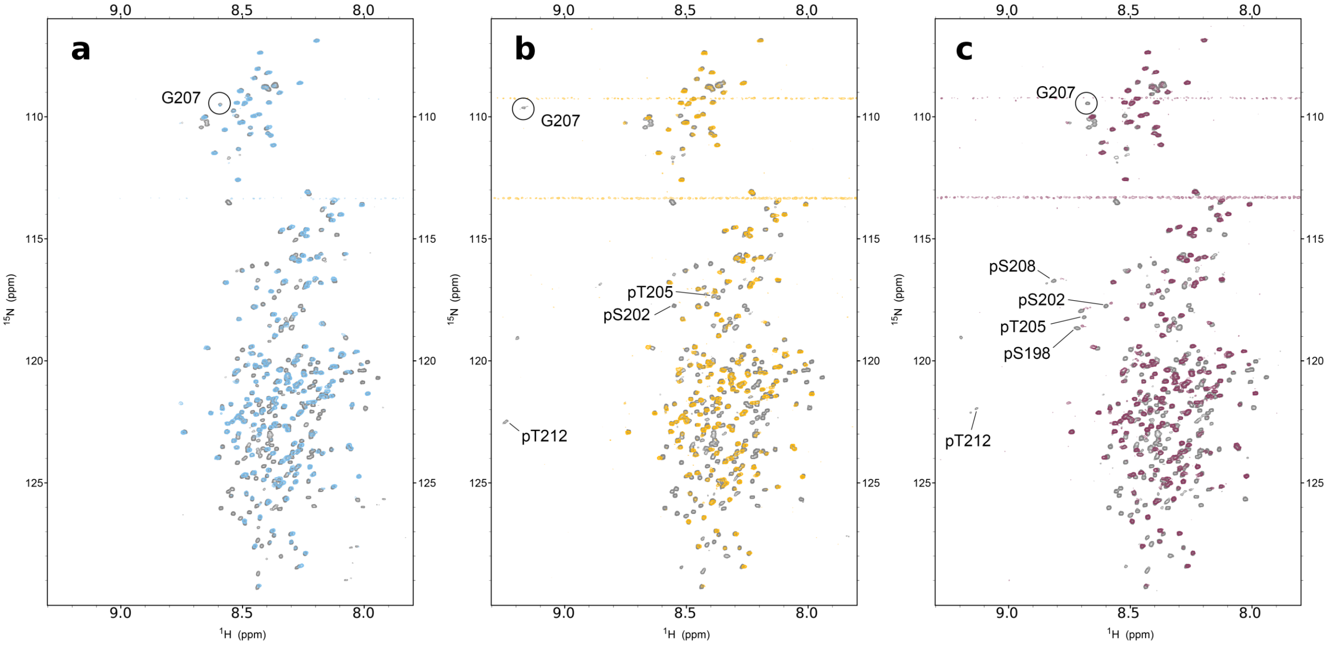


**Supplementary Figure 7. $^{1}H$–$^{15}N$ TROSY spectra of the unphosphorylated and phosphorylated Tau variants in the absence and presence of paclitaxel-stabilized microtubules at 20 °C.** Unphosphorylated Tau variant p-state 0 (**a**), p-state 1 (**b**), and p-state 2 (**c**). In all panels, spectra of the corresponding free Tau variants (20 μM) are shown in grey, whereas spectra recorded in the presence of paclitaxel-stabilized microtubules (40 μM tubulin, 64.6 μM paclitaxel) are shown in sky blue (p-state 0), yellow gold (p-state 1), and plum (p-state 2). The resonance of Gly207 (circled) provides a sensitive reporter of the phosphorylation state within the AT8 region. In p-state 1 induced by CDK2/cyclin A phosphorylation (**b**), G207 resonates at 9.17 ppm ($^{1}H$) / 109.63 ppm ($^{15}N$), a chemical shift characteristic of phosphorylation at Ser202 and Thr205 in the absence of Ser208 phosphorylation, as previously reported by Despres *et al.*[19]. Upon additional phosphorylation of Ser208 in p-state 2 (**c**), the G207 resonance shifts to 8.67 ppm ($^{1}H$) / 109.45 ppm ($^{15}N$), confirming the acquisition of the pSer208 modification upon GSK3β phosphorylation and the associated local conformational rearrangement within the AT8 phosphorylation cluster. The characteristic chemical shift change of Gly207 confirms that the sequential kinase treatment generated the expected phosphorylation states prior to analysis of their interaction with microtubules.

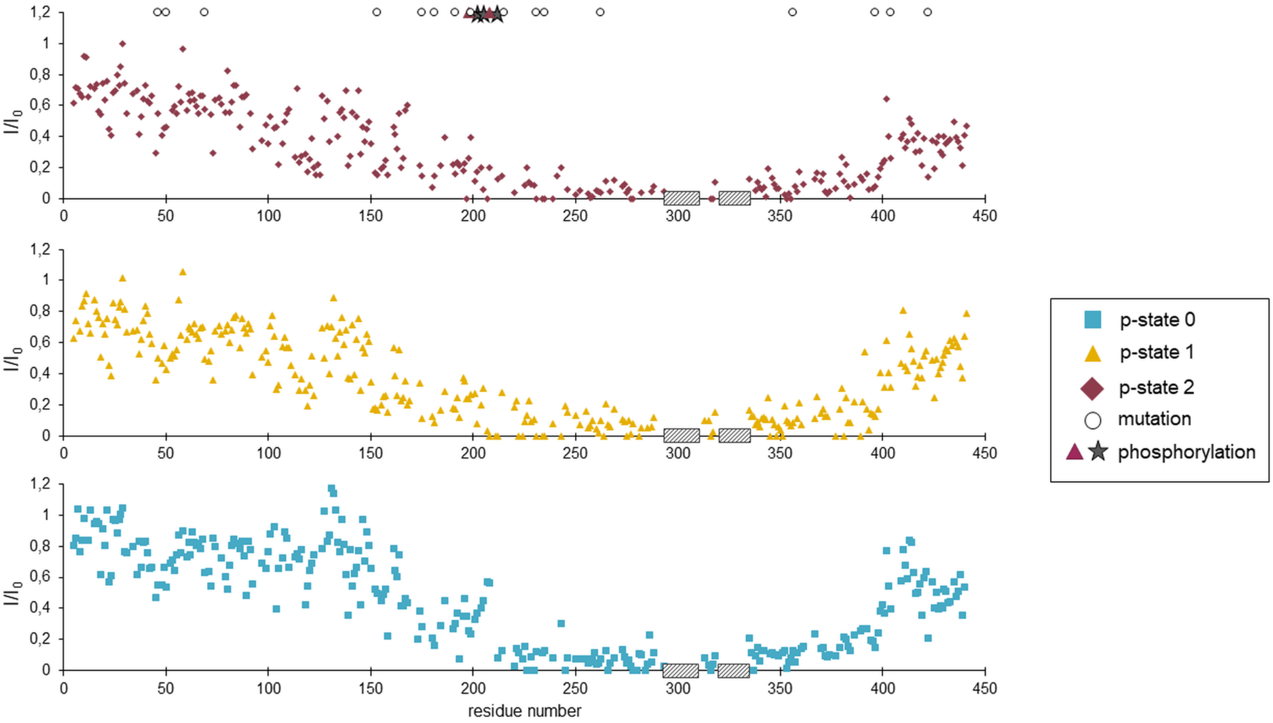


**Supplementary Figure 8. Effect of AT8 progressive phosphorylation on the interaction of Tau with paclitaxel-stabilized microtubules monitored by solution NMR.** Residue-specific intensity ratios ($I/I_0$) measured from $^1H$–$^{15}N$ TROSY spectra of Tau in the presence of paclitaxel-stabilized microtubules (40 μM tubulin, 64.6 μM paclitaxel) relative to free Tau (20 μM) at 20 °C for the unphosphorylated Tau p-state 0 variant (sky blue, bottom), p-state 1 (yellow gold, middle), and p-state 2 (plum, top). Phosphorylated residues within and adjacent to the AT8 region are indicated by black stars and plum triangles for CDK2- and GSK3β-induced phosphorylation, respectively. Mutations of potential Ser/Thr phosphorylation sites targeted by CDK2 or GSK3β into Ala, excluding the targeted AT8 epitope, are indicated by white dots. Regions indicated by hatched boxes correspond to resonances that cannot be unambiguously assigned (PGGG motifs).

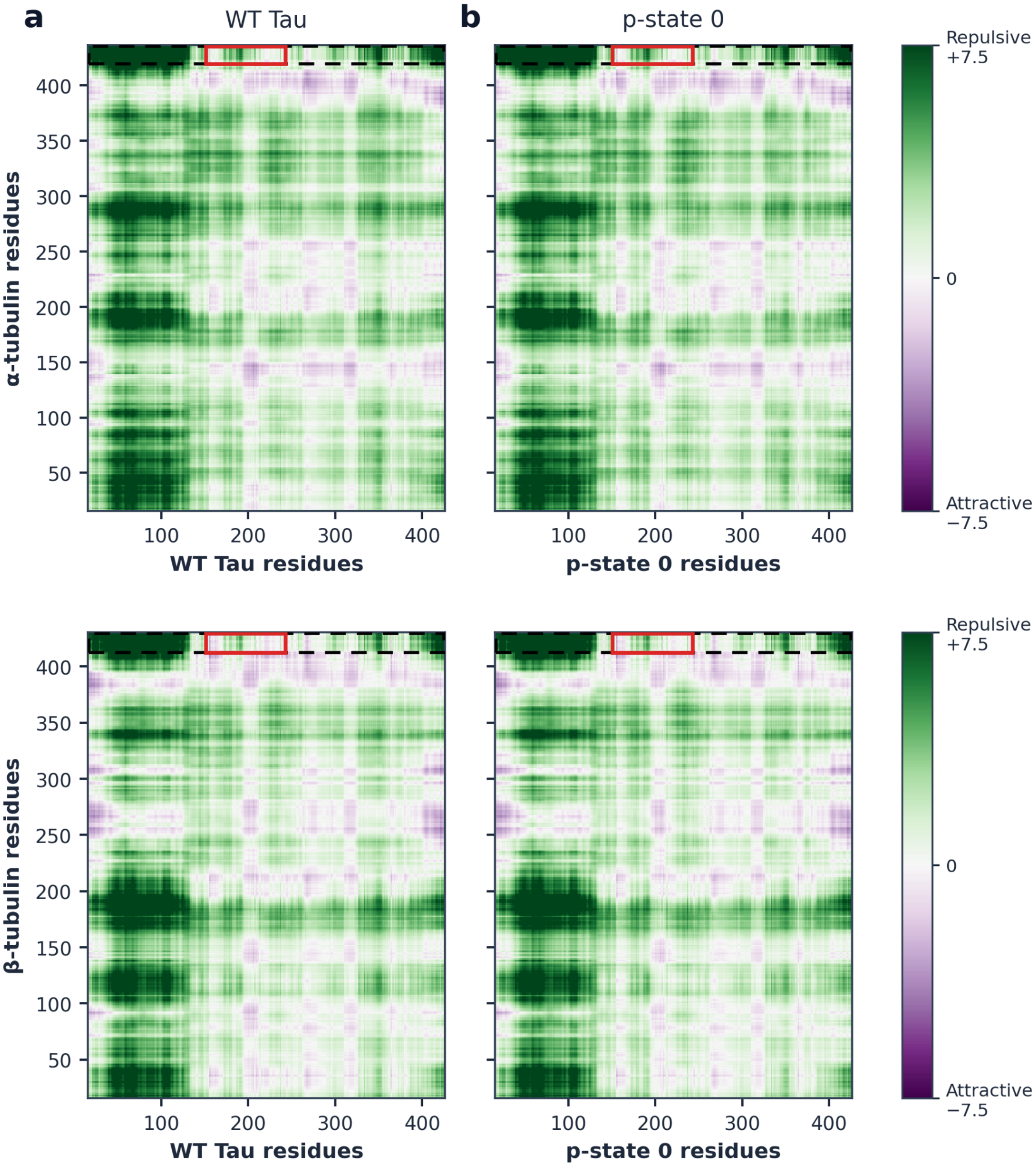



**Supplementary Figure 9. Comparison of interaction landscapes for WT Tau and the unphosphorylated variant with α- and β-tubulin.** Interaction maps using FINCHES online and the CALVADOS 2 force field for **a**, WT Tau and **b**, the unphosphorylated variant p-state 0, each evaluated against α-tubulin (top) and β-tubulin (bottom). The tubulin C-terminal tail (aa 438–451 for α-tubulin and 428–445 for β-tubulin) is indicated by the dashed black rectangle. The proline-rich region (PRR) of Tau (aa 151–243) is indicated by the red rectangle, highlighting the differences in binding propensity between the wild-type and the non-phosphorylated control.

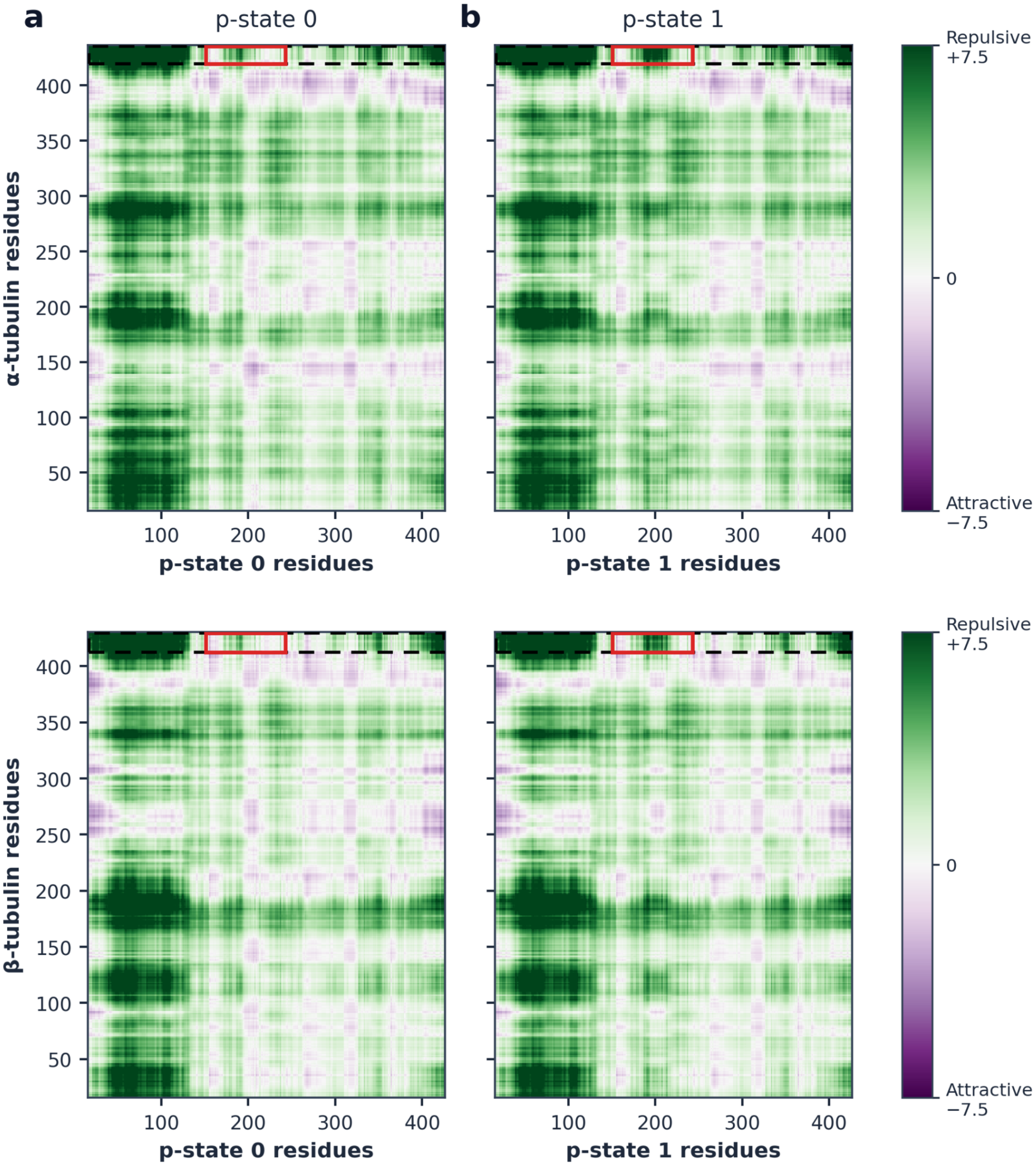



**Supplementary Figure 10. Comparative electrostatic profiles of the unphosphorylated variant and the p-state 1 variant.** Interaction maps using FINCHES online and the CALVADOS 2 force field for **a**, the unphosphorylated variant p-state 0 and **b**, p-state 1, each evaluated against α-tubulin (top) and β-tubulin (bottom). The tubulin C-terminal tail (aa 438–451 for α-tubulin and 428–445 for β-tubulin) is indicated by the dashed black rectangle. The proline-rich region (PRR) of Tau (aa 151–243) is indicated by the red rectangle, highlighting the differences in binding propensity between the non-phosphorylated control and the p-state 1 variant.

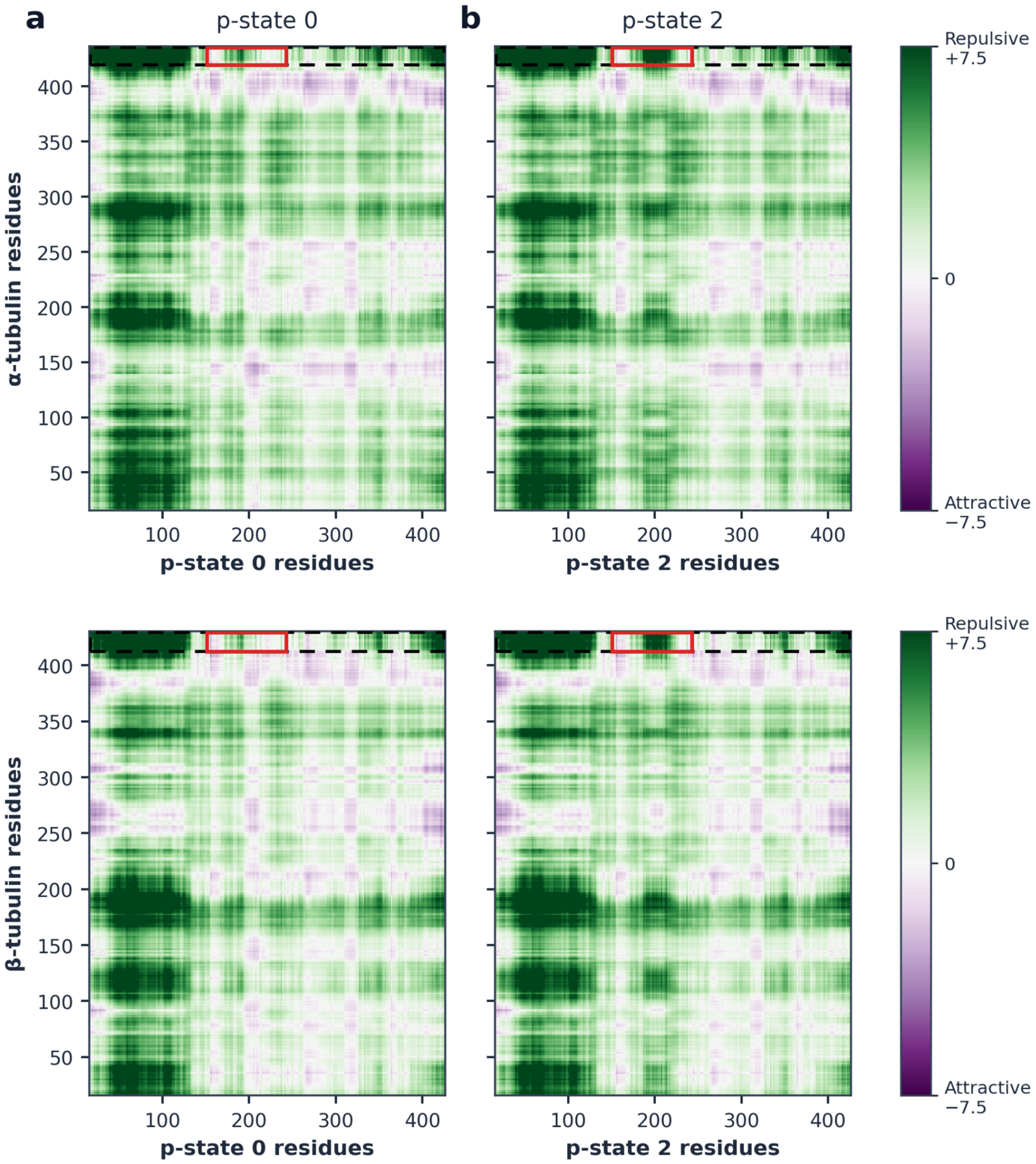


**Supplementary Figure 11. Comparative electrostatic profiles of the unphosphorylated variant and the p-state 2 variant.** Interaction maps using FINCHES online and the CALVADOS 2 force field for **a**, the unphosphorylated variant p-state 0 and **b**, p-state 2, each evaluated against α-tubulin (top) and β-tubulin (bottom). The tubulin C-terminal tail (aa 438–451 for α-tubulin and 428–445 for β-tubulin) is indicated by the dashed black rectangle. The proline-rich region (PRR) of Tau (aa 151–243) is indicated by the red rectangle, highlighting the differences in binding propensity between the non-phosphorylated control and the p-state 2 variant.

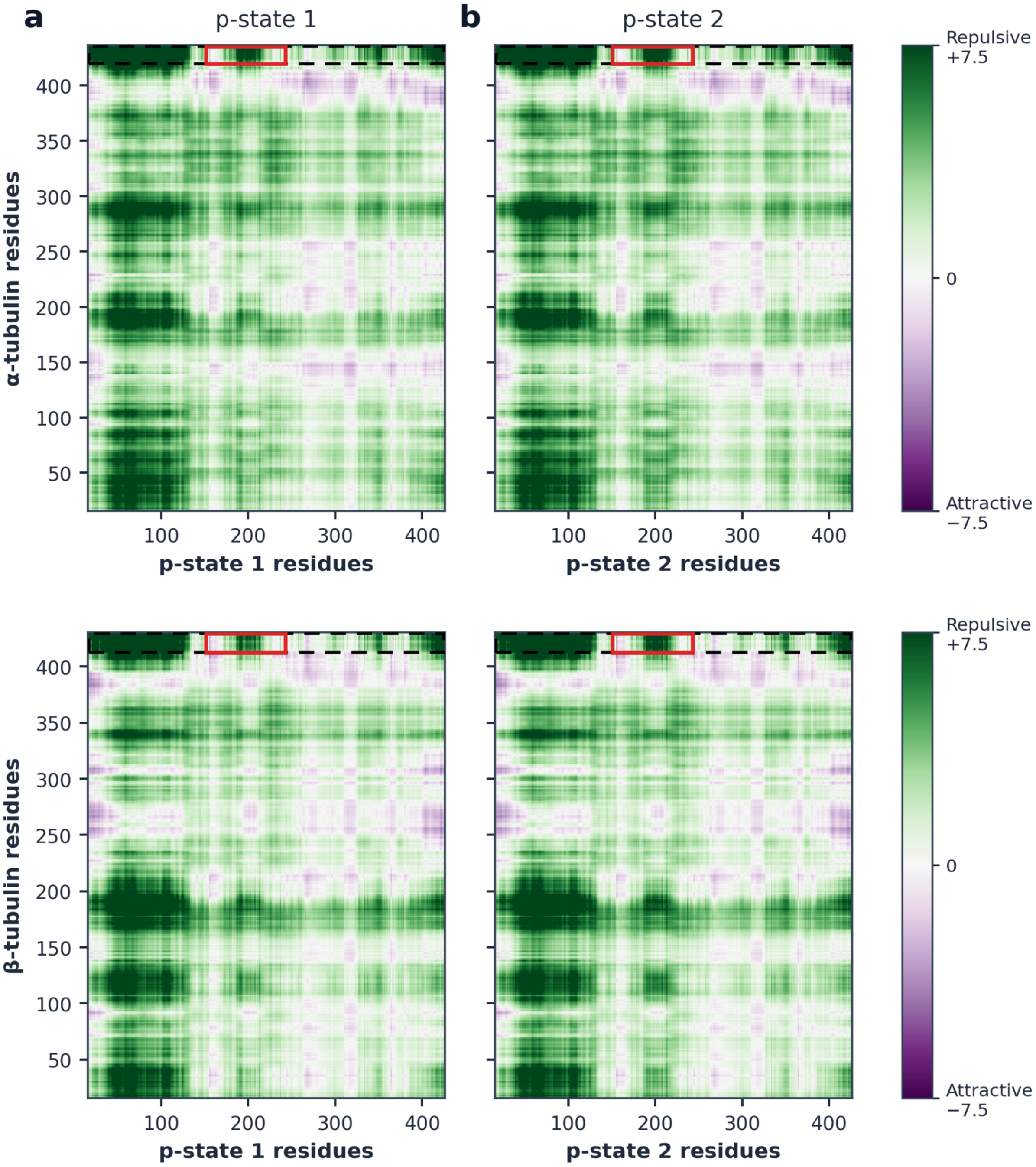


**Supplementary Figure 12. Comparative electrostatic profiles of the p-state 1 and the p-state 2 variant.** Interaction maps using FINCHES online and the CALVADOS 2 force field for **a**, p-state 1 and **b**, p-state 2, each evaluated against α-tubulin (top) and β-tubulin (bottom). The tubulin C-terminal tail (aa 438–451 for α-tubulin and 428–445 for β-tubulin) is indicated by the dashed black rectangle. The proline-rich region (PRR) of Tau (aa 151–243) is indicated by the red rectangle, highlighting the differences in binding propensity between the p-state 2 and the p-state 1 variant.

### Supplementary Note 1. Estimation of Tau binding under NMR conditions

Concentrations are expressed in μM. Subscripts $t$, $f$ and $b$ denote total, free and microtubule (MT)-bound Tau, respectively. $[\text{Tub}]_t$ denotes the total concentration of polymerized tubulin in heterodimer equivalents. Calculations used $[\text{Tau}]_t = 20$ μM and $[\text{Tub}]_t = 40$ μM.

#### One-site binding model

The molar ratio of MT-bound Tau to total tubulin ($B$) was calculated using the apparent maximum binding capacity ($B_{\text{max}}$) and dissociation constant ($K_{\text{D}}$):

$$B = \frac{[\text{Tau}]_b}{[\text{Tub}]_t} = B_{\text{max}} \frac{[\text{Tau}]_f}{K_{\text{D}} + [\text{Tau}]_f} \tag{1}$$

The Tau mass balance was imposed for both models:

$$[\text{Tau}]_t = [\text{Tau}]_f + [\text{Tau}]_b \tag{2}$$

Combining equations (1) and (2) gives the physically relevant solution for bound Tau:

$$[\text{Tau}]_b = \frac{A - \sqrt{(A^2 - 4[\text{Tau}]_t \, B_{\text{max}} \, [\text{Tub}]_t)}}{2} \quad \text{where} \quad A = [\text{Tau}]_t + B_{\text{max}}[\text{Tub}]_t + K_{\text{D}} \tag{3}$$

#### Combined saturable and linear binding model

For p-state 2, the combined model included a saturable term with parameters $B_{\text{max}}^{\text{sat}}$ and $K_{\text{D}}^{\text{sat}}$ and a linear term with coefficient $\alpha$ ($\mu\text{M}^{-1}$):

$$B = B_{\text{max}}^{\text{sat}} \frac{[\text{Tau}]_f}{K_{\text{D}}^{\text{sat}} + [\text{Tau}]_f} + \alpha[\text{Tau}]_f \tag{4}$$

Substitution into equation (2) gives the positive root for free Tau:

$$[\text{Tau}]_f = \frac{-b + \sqrt{(b^2 - 4ac)}}{2a} \tag{5}$$

$$\text{where} \quad a = 1 + \alpha[\text{Tub}]_t \,; \quad b = aK_{\text{D}}^{\text{sat}} + B_{\text{max}}^{\text{sat}}[\text{Tub}]_t - [\text{Tau}]_t \,; \quad c = -K_{\text{D}}^{\text{sat}}[\text{Tau}]_t$$

#### Free and bound fractions and site occupancy

For both models, the fractions of free and MT-bound Tau were obtained from the corresponding concentrations:

$$f_{\text{free}} = \frac{[\text{Tau}]_f}{[\text{Tau}]_t} \quad \text{and} \quad f_{\text{bound}} = \frac{[\text{Tau}]_b}{[\text{Tau}]_t} \tag{6}$$

The fractional occupancy of saturable sites ($\theta$) was calculated using equation (7), with $K_{\text{D}}^{\text{sat}}$ replacing $K_{\text{D}}$ for the combined model:

$$\theta = \frac{[\text{Tau}]_f}{K_{\text{D}} + [\text{Tau}]_f} \tag{7}$$

#### Contributions to p-state 2 binding

The two terms in equation (4) were multiplied by the total tubulin concentration to express each contribution in μM:

$$[\text{Tau}]_{b,\text{sat}} = [\text{Tub}]_t \, B_{\text{max}}^{\text{sat}} \frac{[\text{Tau}]_f}{K_{\text{D}}^{\text{sat}} + [\text{Tau}]_f} \tag{8}$$

$$[\text{Tau}]_{b,\text{lin}} = \alpha[\text{Tub}]_t[\text{Tau}]_f \tag{9}$$

The percentage of total binding attributed to the linear term was calculated as:

$$P_{\text{lin}} = 100 \times \frac{[\text{Tau}]_{b,\text{lin}}}{[\text{Tau}]_b} \tag{10}$$

At the predicted free Tau concentration of 1.249 μM, the saturable and linear terms contributed 17.003 μM and 1.748 μM, respectively. The linear term accounted for 9.32% of predicted binding. These terms describe contributions to the fitted isotherm and do not establish the existence of two distinct molecular populations.

### Supplementary Table 1. Predicted Tau binding under NMR conditions

The estimates use the central values of the co-sedimentation fit parameters (Fig. 3) at a total Tau concentration of 20 μM and a polymerized tubulin concentration of 40 μM.

| Parameter | p-state 0 | p-state 1 | p-state 2 | p-state 2 |
| --- | --- | --- | --- | --- |
| **Binding model** | **One-site** | **One-site** | **One-site** | **Saturable + linear** |
| Apparent $K_D$ (μM) | 0.042 | 0.286 | 0.459 | 0.132 |
| Maximum capacity (mol/mol) | 0.49 | 0.64 | 0.70 | 0.47 |
| Linear coefficient $\alpha$ ($μM^{-1}$) | — | — | — | 0.035 |
| Free Tau (μM) | 1.113 | 0.849 | 0.973 | 1.249 |
| MT-bound Tau (μM) | 18.887 | 19.151 | 19.027 | 18.751 |
| Free Tau (%) | 5.56 | 4.25 | 4.87 | 6.24 |
| **MT-bound Tau (%)** | **94.44** | **95.75** | **95.13** | **93.76** |
| Bound Tau/tubulin (mol/mol) | 0.472 | 0.479 | 0.476 | 0.469 |
| Saturable site occupancy (%) | 96.4 | 74.8 | 68.0 | 90.4 |
| Saturable contribution (μM) | 18.887 | 19.151 | 19.027 | 17.003 |
| Linear contribution (μM) | — | — | — | 1.748 |
| Linear share of binding (%) | — | — | — | 9.32 |

*For the combined model, the dissociation constant, maximum capacity and site occupancy refer to the saturable component. Dashes (—) indicate terms absent from the model. Values are predictions extrapolated from co-sedimentation assays at 5 μM tubulin to NMR conditions at 40 μM tubulin (both at 20 °C) without propagation of fit uncertainties.*
